# ICECAP: A capture-based CRISPR diagnostic platform that decouples target recognition from nuclease activity

**DOI:** 10.64898/2026.12.14.773928

**Authors:** Chelsey A. Smith, Elaine Jarvis, Tara Simpson, Ryan M. Howard, Robinson Mikowlski, Richard Winegar, Julie L. Lucas

## Abstract

CRISPR diagnostics typically rely on target-activated collateral cleavage and often require nucleic acid amplification to achieve useful sensitivity. Here, we introduce ICECAP (Immobilized CRISPR Enriches Captured Target Pathogens), a capture-based CRISPR diagnostic architecture that decouples target recognition from nuclease activity. By introducing defined mismatches into guide RNAs, Cas13 complexes retain sequence-specific binding while losing catalytic activity, enabling direct target capture without cleavage. Immobilized Cas13-dcrRNA complexes were evaluated against a panel of 25 bacterial, viral, fungal, and antimicrobial resistance targets. Most assays detected ≤10^3 copies per reaction, with selected assays detecting as few as 10 copies. Receiver Operating Characteristic (ROC) analysis demonstrated strong target discrimination, while inclusivity and exclusivity studies confirmed broad target coverage with minimal cross-reactivity. We further demonstrate proof-of-concept discrimination of selected SARS-CoV-2 variants. These findings establish target capture as a distinct CRISPR diagnostic paradigm and provide a foundation for future quantitative and multiplexed molecular detection.

## INTRODUCTION

Rapid, sensitive, and reliable detection of nucleic acids underpins modern diagnostics for infectious disease surveillance, antimicrobial resistance monitoring, and environmental biosafety. While polymerase chain reaction (PCR) remains the gold standard for sensitivity and specificity, its dependence on thermal cycling, complex instrumentation, and centralized laboratories limits deployment in low-resource or field-forward settings^1, 2^. These constraints have driven interest in alternative molecular diagnostic strategies capable of achieving high specificity with simplified workflows and minimal infrastructure.

Clustered regularly interspaced short palindromic repeats (CRISPR) and their associated Cas proteins have emerged as a powerful foundation for molecular diagnostics due to their programmable sequence recognition and intrinsic enzymatic activities. Originally identified as unusual clustered repeat loci in bacterial and archaeal genomes, CRISPR-Cas systems were subsequently recognized as adaptive immune mechanisms that acquire sequences from invading phages and mobile genetic elements to provide sequence-specific defense against future infection^3–5^. The subsequent discovery that Cas13 and Cas12 enzymes exhibit target-activated collateral nuclease activity provided a mechanism for coupling molecular recognition to signal generation and laid the foundation for CRISPR-based diagnostics^6, 7^.

The two most influential CRISPR diagnostic platforms, SHERLOCK and DETECTR, exploit the collateral cleavage activities of Cas13 and Cas12, respectively. SHERLOCK employs Cas13, an RNA-guided RNase, to detect RNA targets directly or DNA targets following recombinase polymerase amplification (RPA) and *in vitro* transcription. Upon target recognition, Cas13 nonspecifically cleaves nearby single-stranded RNA reporters, producing fluorescent or lateral flow readouts^8^. DETECTR uses Cas12a, which recognizes double-stranded DNA and triggers nonspecific cleavage of single-stranded DNA reporters, enabling detection of viral and bacterial targets with simplified instrumentation^7^. Together, these platforms established CRISPR diagnostics as viable alternatives to PCR, offering rapid assay development, high analytical specificity, and compatibility with portable formats ^7, 8^.

Despite their impact, canonical CRISPR diagnostics rely heavily on upstream nucleic acid amplification to achieve clinically relevant sensitivity. Isothermal amplification methods such as recombinase polymerase amplification (RPA) and loop-mediated isothermal amplification (LAMP) are typically required to elevate target concentrations into the effective operating range of Cas enzymes ^9–11^. While amplification improves sensitivity, it introduces well recognized limitations, including non-specific amplification products, risk of carryover contamination, extended assay development time, and challenges for quantitative interpretation ^11–13^. These issues mirror those encountered in PCR-based diagnostics and constrain the ability of CRISPR platforms to fully realize their promise as simple, field-deployable assays.

The persistence of amplification arises from fundamental kinetic constraints of CRISPR enzymes. Quantitative analyses of Cas12 and Cas13 trans-cleavage kinetics demonstrated that, in amplification-free formats, most commonly used enzymes are limited to limits of detection in the picomolar range, regardless of readout modality. These findings clarified that sensitivity in cleavage-based CRISPR diagnostics is governed not by guide RNA specificity, but by the rate and extent of collateral nuclease activity relative to background signal^12, 13^. As a result, amplification has remained a practical necessity rather than a design choice.

In response, significant effort has focused on developing amplification-free CRISPR diagnostic strategies that enhance enzymatic signal generation. Recent work identified Cas12a2 as an unusually potent nuclease capable of achieving sub-attomolar RNA detection without pre-amplification under optimized biochemical conditions ^14^. Other approaches employ split activators, cooperative crRNA designs, Cas13 anti-tag biology, or autocatalytic feedback loops to improve signal-to-noise ratios and effectively substitute chemical amplification for enzymatic turnover ^15–17^. While these strategies represent important advances, they remain fundamentally dependent on active nuclease cleavage, leading to signal saturation, compressed dynamic range, and practical limitations in multiplexed detection ^17, 18^.

An alternative and comparatively underexplored strategy is to decouple target recognition from enzymatic cleavage altogether. Defined mismatches are introduced into the crRNA, creating deactivating crRNA (dcrRNA), and rendering Cas–crRNA complexes catalytically inactive while retaining high-affinity binding to complementary nucleic acids^19^. Immobilization of these complexes enables direct capture of target molecules, which are subsequently detected using a fluorescence-based readout. Binding-based CRISPR diagnostics represent a fundamentally different design strategy from cleavage-driven systems. Because signal generation arises from target capture rather than enzymatic turnover, assay output is linked directly to target occupancy. This architecture avoids collateral reporter cleavage, may facilitate quantitative interpretation, and is readily adaptable to spatially resolved and bead-based multiplexing formats. Consequently, capture-based CRISPR systems could complement existing cleavage-based platforms while expanding the design space available for CRISPR diagnostics.

Here, we present ICECAP (Immobilized CRISPR Enriches Captured Target Pathogens), an amplification-free CRISPR diagnostic chemistry that exploits sequence-specific binding of inactive Cas–dcrRNA complexes to directly capture target nucleic acids. By immobilizing Cas–dcrRNA complexes and converting binding events into fluorescent readouts without enzymatic cleavage, ICECAP establishes a distinct mechanistic paradigm for CRISPR diagnostics. This approach decouples molecular recognition from enzymatic amplification, enabling multiplexable, amplification-free detection while preserving the programmability and specificity that define CRISPR-based systems.

In this study, we demonstrate ICECAP performance using a panel of 25 pathogens of public health importance. These include upper and lower respiratory bacteria and viruses, bacterial anti-microbial resistance (AMR) genes, fungal pathogens, select agents, hemorrhagic fever viruses, and endogenous controls. In addition, several variant assays were tested to determine whether alterations in CRISPR guide RNAs can distinguish single-nucleotide polymorphisms (SNPs) with specificity. We evaluated dynamic range, sensitivity, specificity, inclusivity, exclusivity, control assay performance, and SNP discrimination across the ICECAP panel.

## RESULTS

### Panel Design

A comprehensive assay panel was developed to evaluate ICECAP performance across a diverse set of clinically and public health–relevant targets. The panel included 25 pathogens spanning Gram-positive and Gram-negative bacteria, an acid-fast bacterium, fungi, RNA and DNA viruses, and antimicrobial resistance (AMR) genes (Supplement 1). Assays were designed at multiple taxonomic levels, including genus-, species-, subspecies-, and subtype-specific targets, enabling evaluation of both broad and highly specific detection capabilities.

### ICECAP chemistry, crRNA screening, and dcrRNA design

ICECAP relies on immobilized, biotinylated deactivating crRNAs (dcrRNAs) bound to Cas proteins on a streptavidin-coated surface. Introduction of mismatches at positions 5–8 of the protospacer abolishes nuclease activity while preserving target binding, enabling capture of nucleic acids without cleavage^19^ (Figure 1A). Target nucleic acids were fluorescently labeled and detected using an antibody-based signal amplification strategy (Figure 1B).

**Figure 1.**
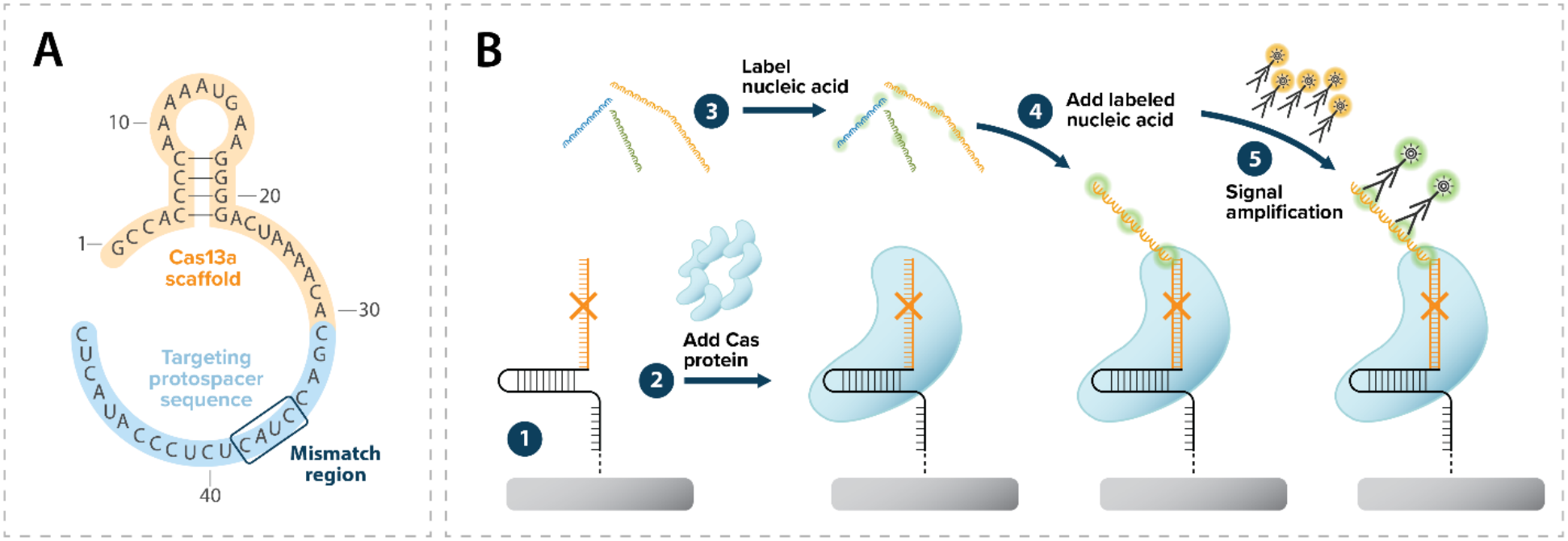
ICECAP assay chemistry and deactivating crRNA (dcrRNA) strategy. **(A)** An active CRISPR RNA (crRNA) is converted into a deactivating crRNA (dcrRNA) by introducing mismatches in the protospacer region. These mismatches abolish nuclease activity while preserving target binding by the Cas–crRNA complex, enabling sequence-specific capture without collateral cleavage. **(B)** Biotinylated dcrRNAs are immobilized on a streptavidin-coated surface and combined with Cas protein to form ribonucleoprotein (RNP) capture complexes. The complexes capture fluorescently labeled target nucleic acids. Anti-cyanine antibodies and quantum dot-conjugated secondary antibodies provide a fluorescence readout of captured target.

For each target, candidate crRNAs were first screened in a solution-based assay, and the best-performing designs were converted into dcrRNAs. Secondary structure and specificity were verified bioinformatically prior to synthesis (Supplement 2).

### Dynamic Range

Dynamic range was assessed as part of the first-stage analytical signal characterization, prior to establishment of a global classification threshold. At this stage, assay performance was defined by statistical separability between target-containing samples and buffer controls. Across six 10-fold dilutions, most assays demonstrated statistically significant increases in signal relative to buffer controls (Wilcoxon rank-sum test), with detectable separation observed at or below 1,000 copies per reaction for the majority of targets and as low as 10 copies per reaction for select assays (Supplement 3, Figure 2). Signal responses generally spanned more than four orders of magnitude, demonstrating a broad dynamic range across diverse target classes (Figure 2).

**Figure 2.**
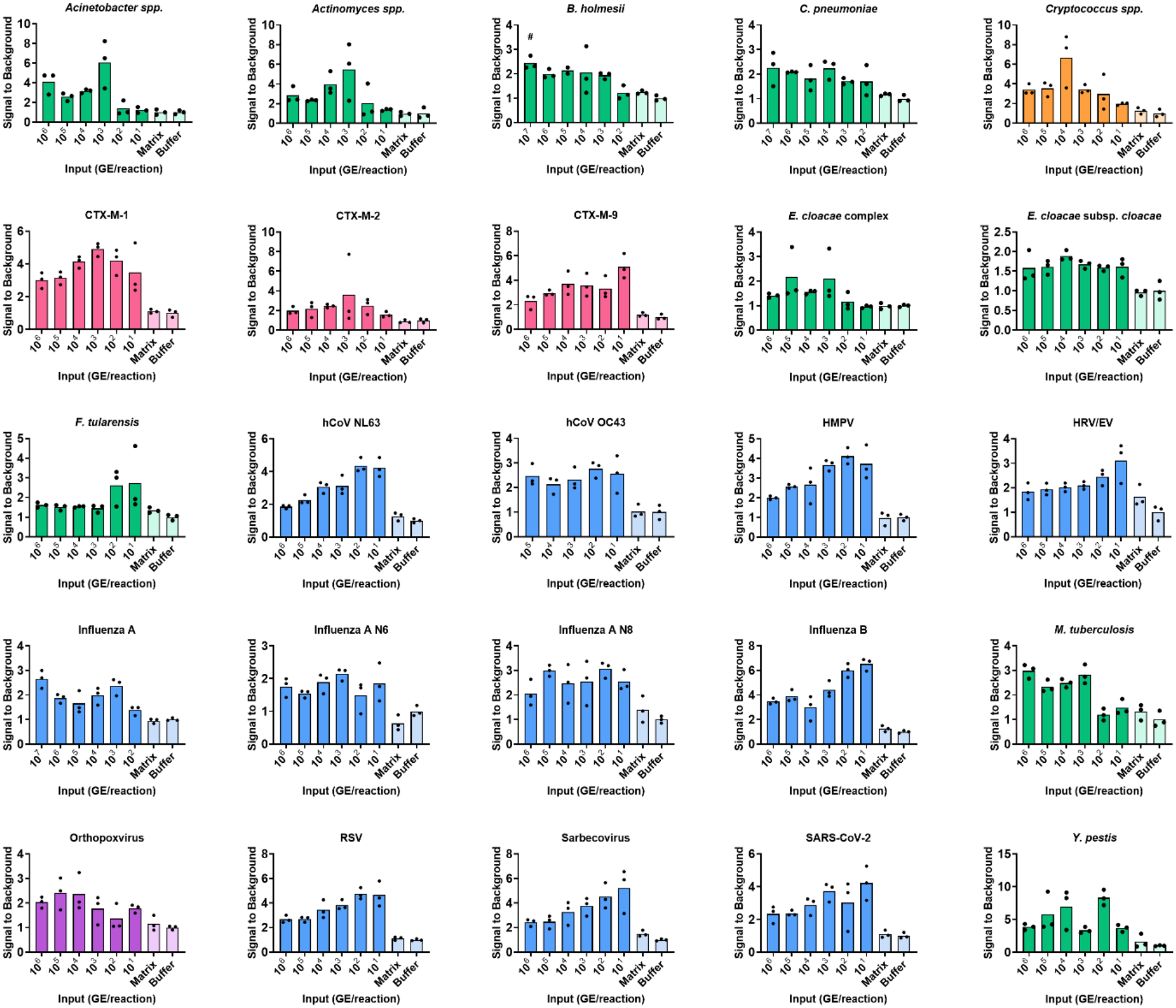
Dynamic range characterization across the ICECAP pathogen panel. Twenty-five assays were evaluated using six 10-fold serial dilutions of target nucleic acid spiked into extracted matrix. Bars represent mean signal-to-background ratios and points represent individual triplicate measurements. Most assays demonstrated significant separation from matrix controls at or below 1,000 copies per reaction, with several targets producing detectable signal at inputs as low as 10 copies per reaction. Across the panel, assay responses generally spanned at least four orders of magnitude, demonstrating robust analytical performance over a broad concentration range. Preliminary limits of detection were determined based on statistical separation from matrix controls using the Wilcoxon rank-sum test.

### Analytical Sensitivity and Specificity

Following first-stage signal characterization, assay performance was evaluated under a classification framework using ROC analysis and threshold-based metrics. For this study, 12 replicates of each target were evaluated on either 2 or 3 separate days, for a total of 24-36 replicates per target assay. For each assay, the same number of matrix-only replicates were run on each day, for a total of 24-36 negative replicates. Targets and strains were the same as those used in the dynamic range evaluation (Supplement 1). All targets were spiked at 1,000 copies per reaction, except for Orthopoxvirus, which was evaluated at its preliminary LoD of 10,000 copies per reaction. Results were analyzed across all days and by day (Figure 3). Overall, all assays had significantly higher signal in target than in matrix, using the Wilcoxon Rank Sum test (Figure 3A), with most assays demonstrating a significantly higher signal for each day tested (Figure 3B).

**Figure 3.**
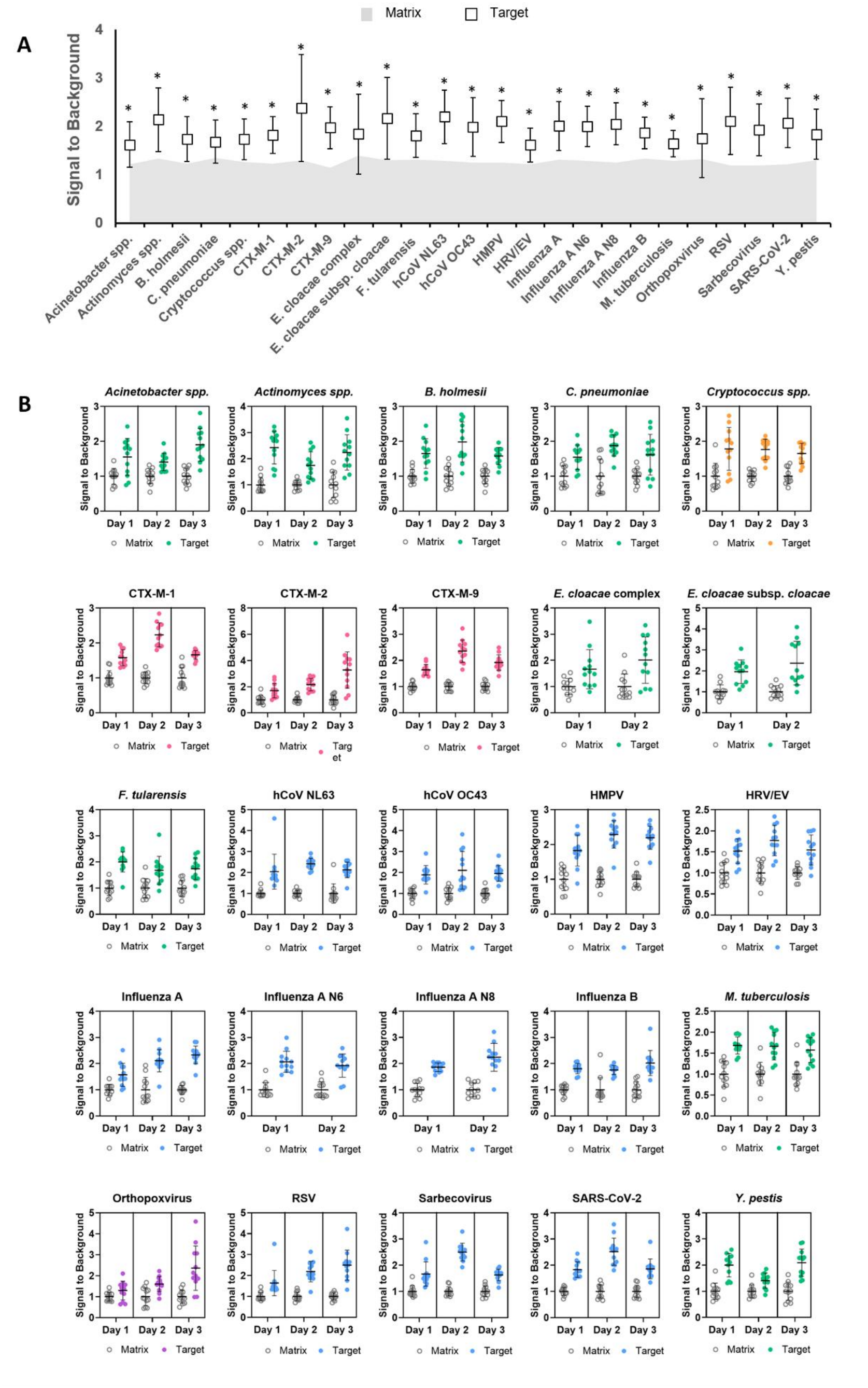
Analytical evaluation of ICECAP assay performance at fixed target concentration. Assays were evaluated using 24-36 target-positive and matrix-only replicates collected over two or three independent testing days. Targets were tested at 1,000 copies per reaction, except Orthopoxvirus, which was evaluated at 10,000 copies per reaction. **(A)** Mean signal-to-background ratios for target and matrix samples pooled across all testing days. The gray shaded region represents the mean plus standard deviation of matrix-only samples for each assay. Open boxes represent the mean signal-to-background ratio of target-positive samples, and error bars indicate standard deviation. *p ≤ 0.05 by Wilcoxon Rank Sum test. **(B)** Assay performance separated by testing day, demonstrating reproducible discrimination between target-containing and matrix-only samples. Individual points represent replicate measurements; horizontal bars indicate the mean and error bars indicate standard deviation. Statistical significance was evaluated using the Wilcoxon rank-sum test. Across all assays, target-containing samples produced significantly greater signal than matrix controls.

This data set was then used to establish a threshold to determine analytical sensitivity and specificity. We performed a Receiver Operating Characteristic (ROC) analysis to characterize overall discrimination. ROC analysis demonstrated strong discrimination between target and matrix samples (Figure 4A, Supplement 4). Across assays, pooled AUCs were generally high. Two assays demonstrated perfect discrimination (AUC = 1.0), 19 demonstrated excellent discrimination (AUC ≥ 0.9), and the remaining four demonstrated good discrimination (AUC ≥ 0.8) (Figure 4A, Supplement 4). Assay-specific thresholds derived from ROC analysis averaged approximately 1.5 on the signal-to-background scale across all assays and 1.45 among assays with sensitivity above 90%. Using the same pooled dataset, we compared analytical sensitivity and specificity at both thresholds (Figure 4B). We selected 1.5 as the common positivity threshold because it maintained approximately 95% specificity across the panel. Lowering the threshold to 1.45 produced a modest gain in sensitivity (approximately 3%), primarily among lower-performing assays, but reduced overall specificity. High-performing assays maintained at least 95% specificity at both thresholds, suggesting that differences among assays had a greater effect on the sensitivity–specificity trade-off than the choice between these two thresholds.

**Figure 4.**
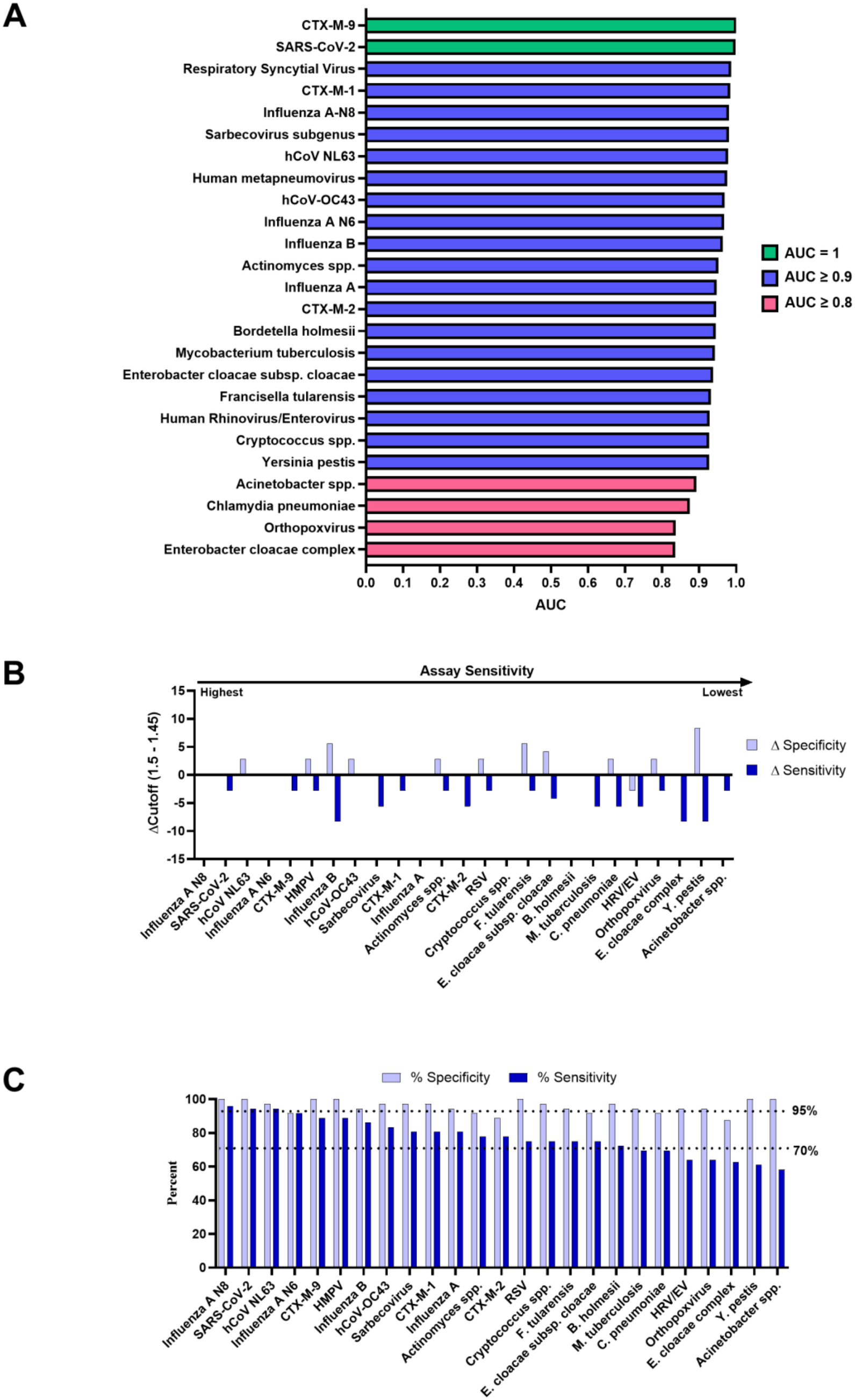
Receiver operating characteristic (ROC) analysis and establishment of a global positivity threshold. **(A)** Area under the ROC curve (AUC) for each assay calculated using pooled target and matrix data. Most assays demonstrated excellent discrimination (AUC ≥ 0.9), while the remaining assays showed good discrimination (AUC ≥ 0.8). **(B)** Comparison of assay sensitivity and specificity using candidate threshold values derived from ROC analysis. **(C)** Final analytical sensitivity and specificity for each assay using a global signal-to-background threshold of 1.5. The threshold was selected to maintain approximately 95% specificity across the panel while preserving sensitivity for high-performing assays.

Results for sensitivity and specificity using the 1.5 threshold are shown in Figure 4C and Table 1. Day-to-day performance metrics are provided in Supplement 5 and demonstrated generally consistent assay behavior across independent testing days. Specificity was consistently high (mean approximately 95%), with most assays exceeding 90%. Sensitivity varied by target: several assays achieved ≥90% sensitivity, while the majority fell within 70–89% (Figure 4C, Table 1). High-performing assays (e.g., Influenza A N8, SARS-CoV-2) demonstrated both high sensitivity (>94%) and near-perfect specificity (97–100%).

**Table 1.**
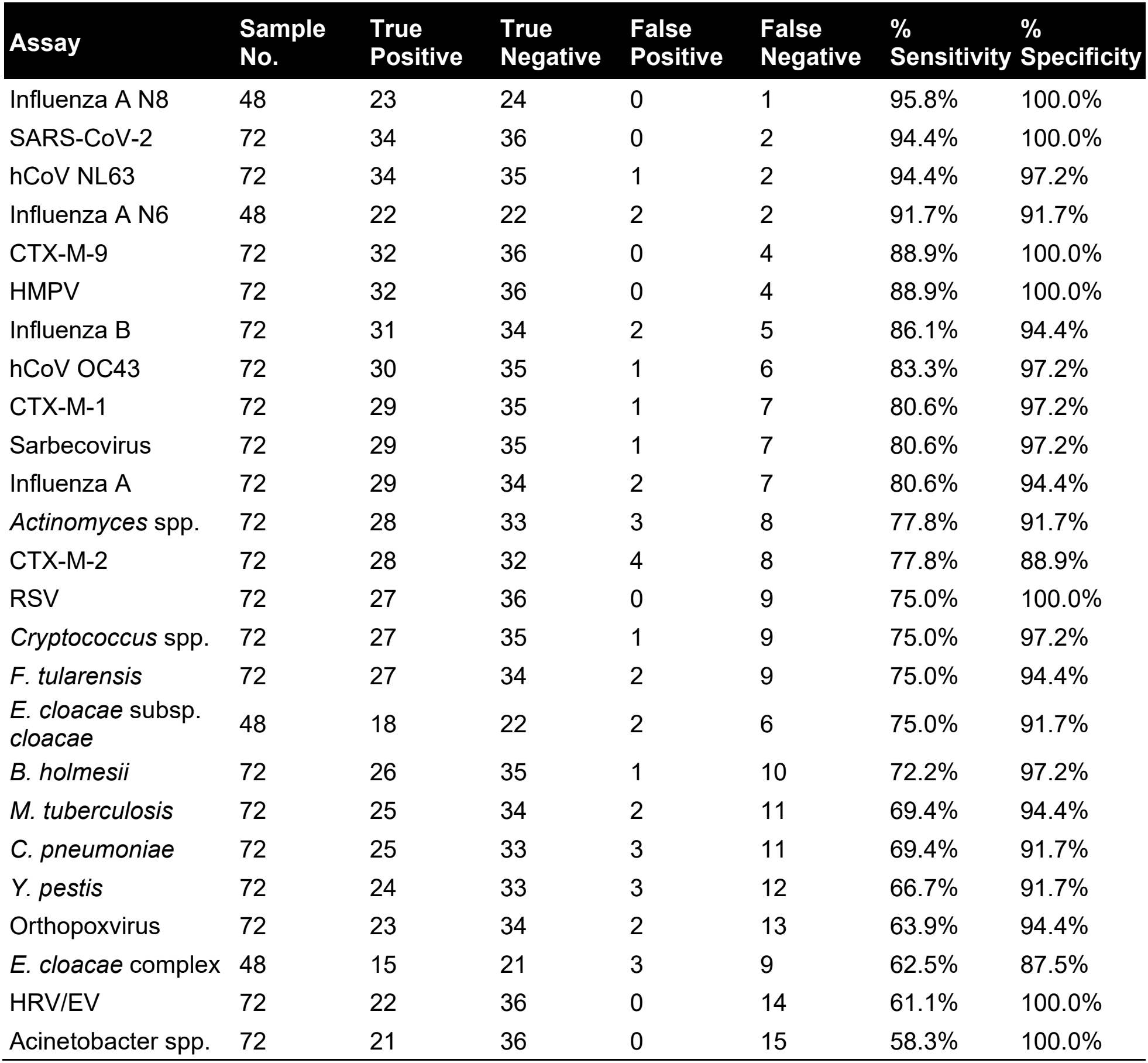
Analytical sensitivity and specificity of ICECAP assays. Results for each assay were pooled across two or three testing days. Sample No. is the total number of target-positive and matrix-only replicate reactions. True positives (TP), true negatives (TN), false positives (FP), false negatives (FN), sensitivity, and specificity were determined using a global positivity threshold of 1.5 established by receiver operating characteristic (ROC) analysis. Specificity averaged approximately 95% across the panel, while sensitivity varied among targets.

| **Assay** | **Sample No.** | **True Positive** | **True Negative** | **False Positive** | **False Negative** | **% Sensitivity** | **% Specificity** |
|---|---|---|---|---|---|---|---|
| Influenza A N8 | 48 | 23 | 24 | 0 | 1 | 95.8% | 100.0% |
| SARS-CoV-2 | 72 | 34 | 36 | 0 | 2 | 94.4% | 100.0% |
| hCoV NL63 | 72 | 34 | 35 | 1 | 2 | 94.4% | 97.2% |
| Influenza A N6 | 48 | 22 | 22 | 2 | 2 | 91.7% | 91.7% |
| CTX-M-9 | 72 | 32 | 36 | 0 | 4 | 88.9% | 100.0% |
| HMPV | 72 | 32 | 36 | 0 | 4 | 88.9% | 100.0% |
| Influenza B | 72 | 31 | 34 | 2 | 5 | 86.1% | 94.4% |
| hCoV OC43 | 72 | 30 | 35 | 1 | 6 | 83.3% | 97.2% |
| CTX-M-1 | 72 | 29 | 35 | 1 | 7 | 80.6% | 97.2% |
| Sarbecovirus | 72 | 29 | 35 | 1 | 7 | 80.6% | 97.2% |
| Influenza A | 72 | 29 | 34 | 2 | 7 | 80.6% | 94.4% |
| *Actinomyces* spp. | 72 | 28 | 33 | 3 | 8 | 77.8% | 91.7% |
| CTX-M-2 | 72 | 28 | 32 | 4 | 8 | 77.8% | 88.9% |
| RSV | 72 | 27 | 36 | 0 | 9 | 75.0% | 100.0% |
| *Cryptococcus* spp. | 72 | 27 | 35 | 1 | 9 | 75.0% | 97.2% |
| *F. tularensis* | 72 | 27 | 34 | 2 | 9 | 75.0% | 94.4% |
| *E. cloacae* subsp. *cloacae* | 48 | 18 | 22 | 2 | 6 | 75.0% | 91.7% |
| *B. holmesii* | 72 | 26 | 35 | 1 | 10 | 72.2% | 97.2% |
| *M. tuberculosis* | 72 | 25 | 34 | 2 | 11 | 69.4% | 94.4% |
| *C. pneumoniae* | 72 | 25 | 33 | 3 | 11 | 69.4% | 91.7% |
| *Y. pestis* | 72 | 24 | 33 | 3 | 12 | 66.7% | 91.7% |
| Orthopoxvirus | 72 | 23 | 34 | 2 | 13 | 63.9% | 94.4% |
| *E. cloacae* complex | 48 | 15 | 21 | 3 | 9 | 62.5% | 87.5% |
| HRV/EV | 72 | 22 | 36 | 0 | 14 | 61.1% | 100.0% |
| Acinetobacter spp. | 72 | 21 | 36 | 0 | 15 | 58.3% | 100.0% |

### Inclusivity and Exclusivity

Inclusivity and exclusivity were evaluated for 10 multi-target assays (Figure 5, Table 2; Supplement 6 lists the organisms and strains included in the inclusivity and exclusivity panels). For inclusivity, most assays successfully detected all or nearly all tested species within the target group at 5,000 copies per reaction. For exclusivity, minimal off-target signal was observed across all assays, with no detectable cross-reactivity above the threshold in exclusivity panels. These results confirm that ICECAP maintains high analytical specificity while enabling broad detection within defined taxonomic groups

**Table 2.** Summary of inclusivity and exclusivity results. Positive detections are reported as the number of replicates exceeding the established positivity threshold divided by the total number tested. Inclusivity organisms represent intended members of the targeted taxonomic group, whereas exclusivity panels contained non-target organisms chosen to evaluate potential cross-reactivity. Most inclusivity samples were detected in all replicates, while exclusivity samples remained below the assay threshold, demonstrating robust specificity.

| **Influenza A** |  | **Sarbecovirus** |  | **Orthopoxvirus** |  |
|---|---|---|---|---|---|
| H1N1 (2009) | 3/3 | SARS-CoV-2 | 3/2 | Vaccinia | 2/3 |
| H1N1 | 2/3 | SARS-CoV | 3/3 | Synthetic Variola | 3/3 |
| H2N2 | 3/3 | Exclusivity 1 | 0/3 | Exclusivity 1 | 0/3 |
| H3N2 | 3/3 |  |  | **Human Rhinovirus/ Enterovirus** |  |
| H3N8 | 3/3 | ***Cryptococcus* spp.** |  | Rhinovirus 39 | 0/3 |
| H4N6 | 3/3 | *C. neoformans* | 3/3 | Rhinovirus 77 | 3/3 |
| H5N2 | 3/3 | *C. gattii* | 3/3 | Rhinovirus 86 | 2/3 |
| H6N2 | 3/3 | Exclusivity 4 | 0/3 | Human Rhinovirus C (HRV-C) | 2/3 |
| H7N7 | 3/3 | ***Actinomyces* spp.** |  | Cocksackievirus A6 | 3/3 |
| H8N4 | 3/3 | *A. israelii* | 3/3 | Enterovirus A71 | 3/3 |
| H9N2 | 3/3 | *A. meyeri* | 2/3 | Cocksackievirus B5 | 1/3 |
| H10N7 | 2/3 | *A. naeslundii* | 3/3 | Echovirus 11 | 1/3 |
| H11N9 | 3/3 | Exclusivity 4 | 0/3 | Cocksackievirus A21 | 2/3 |
| H12N5 | 3/3 | ***Acinetobacter* spp.** |  | Cocksackievirus A24 | 3/3 |
| H13N6 | 3/3 | *A. baumannii* | 3/3 | Enterovirus D68 | 2/3 |
| H14N5 | 3/3 | *A. calcoaceticus* | 3/3 | Exclusivity 2 | 0/3 |
| H15N9 | 3/3 | *A. pittii* | 3/3 |  |  |
| H16N3 | 3/3 | Exclusivity 3 | 0/3 | ***Enterobacter cloacae* complex** |  |
| Exclusivity 2 | 0/3 | ***Francisella tularensis*** |  | *E. asburiae* | 3/3 |
| **Influenza B** |  | *F. tularensis* subsp. holarctica | 3/3 | *E. kobei* | 3/3 |
| Victoria | 2/2 | *F. tularensis* subsp. novicida | 3/3 | *E. hormaechei* | 3/3 |
| Yamagata | 3/3 | *F. tularensis* subsp. tularensis | 3/3 | *E. cloacae* | 3/3 |
| Exclusivity 1 | 0/3 | Exclusivity 4 | 0/3 | Exclusivity 3 | 0/3 |

**Figure 5.**
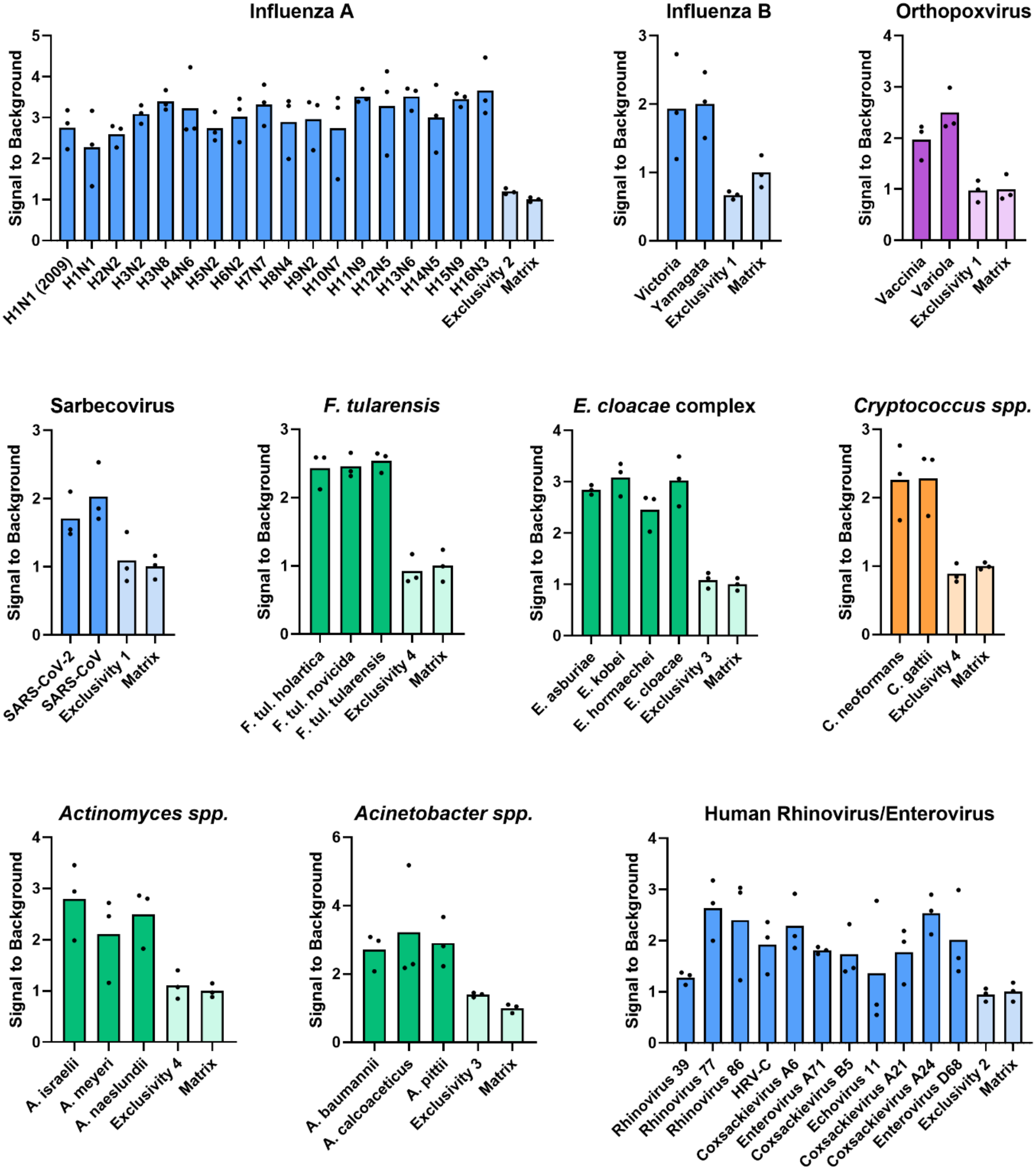
Inclusivity and exclusivity evaluation of multi-target ICECAP assays. Ten assays designed to detect multiple species within a taxonomic group were evaluated using inclusivity and exclusivity panels. Inclusivity testing was performed using clinically relevant target organisms at 5,000 copies per reaction, while exclusivity testing utilized mixtures containing non-target organisms. Bars represent mean signal-to-background ratios and points represent individual triplicate measurements. Most assays detected all or nearly all intended target organisms while demonstrating minimal reactivity against exclusivity panels. These results confirm broad target coverage and strong analytical specificity across diverse organism groups.

### Control Assay Verification

We designed and tested two assays for use as controls in the panel: an internal control for human clinical samples (human 18S) and a process control (bacteriophage MS2). Both assays were diluted across a range of target concentrations to determine performance (Figure 6A). MS2 was able to be detected at all concentrations tested, whereas human 18S was reliably detected at higher concentrations (Figure 6), verifying their suitability as control assays in the panel.

**Figure 6.**
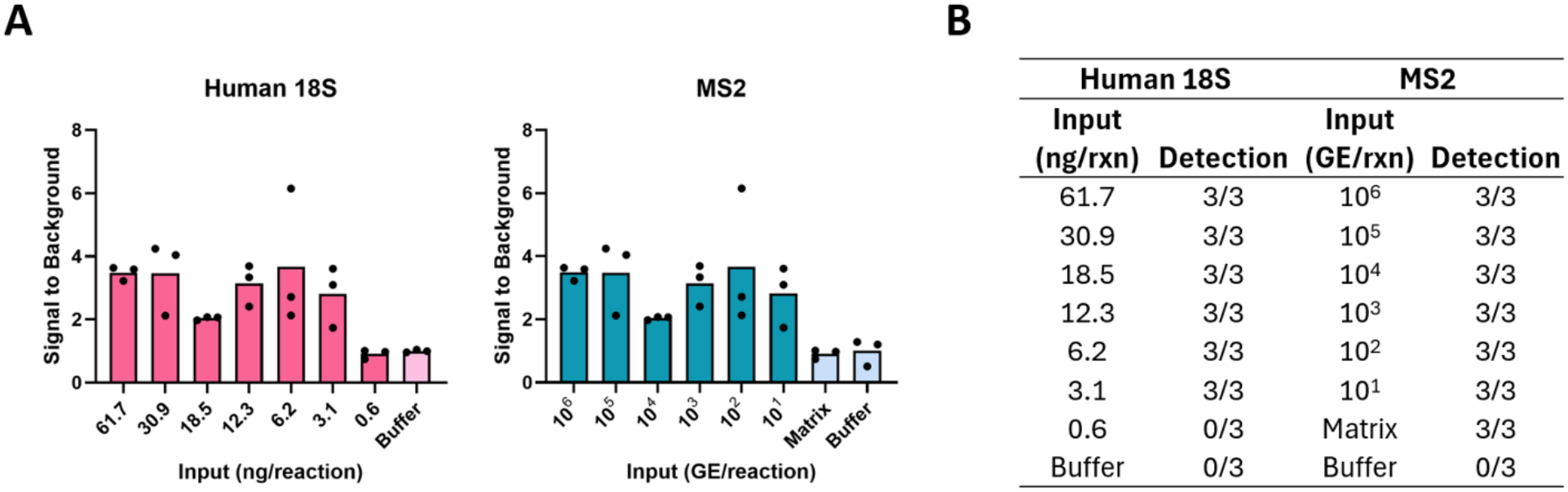
Verification of internal and process control assays. **(A)** Dynamic range analysis of the human 18S internal control assay and bacteriophage MS2 process control assay across serial target dilutions. Bars represent mean signal-to-background ratios for triplicate measurements and points represent individual replicates. **(B)** Detection performance using the established assay threshold. MS2 was consistently detected across all tested concentrations, whereas human 18S was reliably detected at higher input concentrations. These results demonstrate suitability of both assays as controls for future ICECAP panel implementation.

### Variant and SNP detection

To assess ICECAP’s ability to discriminate between single nucleotide polymorphisms (SNPs), fourteen assays against SARS-CoV-2 spike protein mutations were designed. These assays were tested against SARS-CoV-2 wild-type (WA1/2020) and the Alpha, Beta, Gamma, and Delta variant strains (see Methods for strains utilized in testing). Ten assays were designed to detect the mutant strain whereas four assays were designed to detect the wild-type strain. Data was analyzed using the 1.5 threshold and using two statistical methods, an Outlier test and the Wilcoxon-Rank Sum test. Results are shown in Figure 7 and Table 3. One assay, D614G, demonstrated discrimination in all three methods across all replicates; four assays, Mut A570D, Mut A701V, Mut del241/243 and Mut T19R, demonstrated partial discrimination across all three methods; three assays, WT del 241/243. WT P681H, and Mut del 144/145, demonstrated discrimination in two of the three methods; two assays, WT P681R and Mut P681H, demonstrated discrimination in one method and four assays, Mut P681R, Mut D80A, WT T716I and Mut D215G, had no discrimination between wild type and mutant strains in any method. These results demonstrate that ICECAP can achieve SNP-level specificity in certain contexts, though performance is sequence-dependent and requires further optimization.

**Figure 7.**
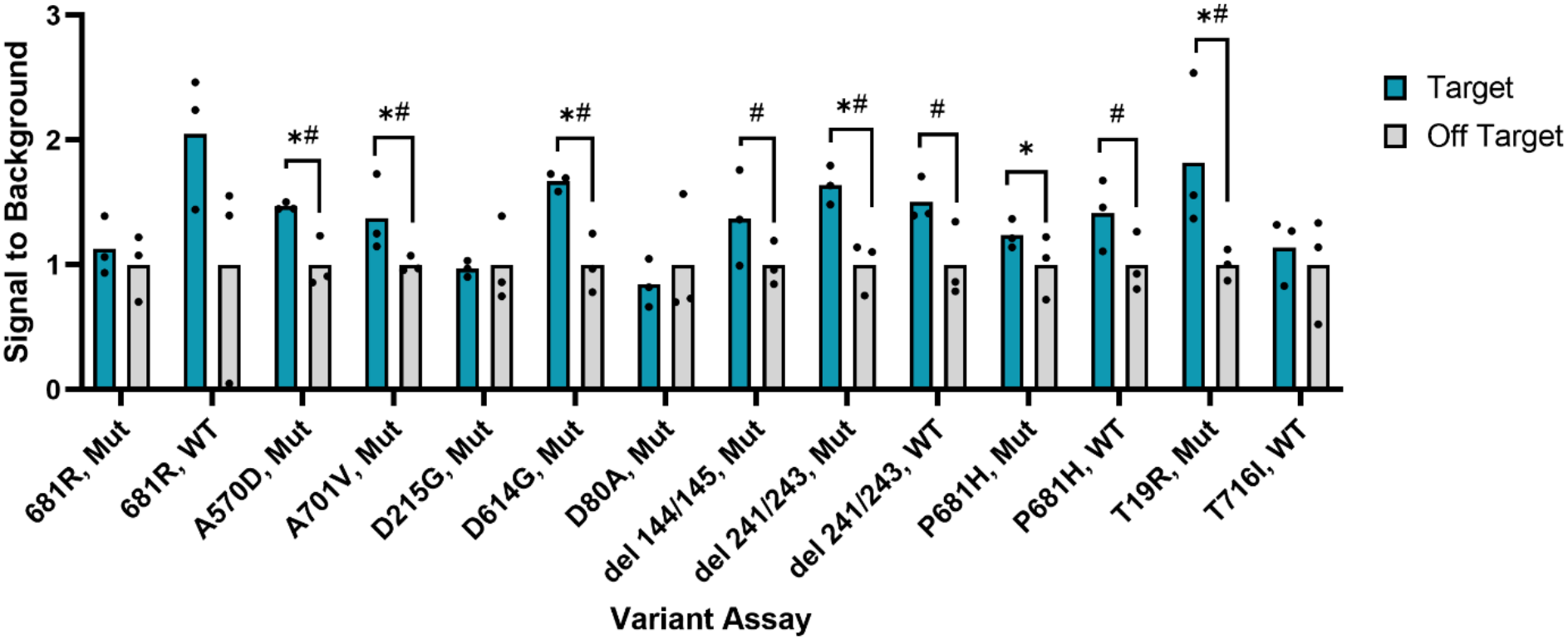
Detection of SARS-CoV-2 variant-associated mutations using ICECAP. Fourteen assays designed to detect SARS-CoV-2 spike protein mutations were evaluated against wild-type virus and Alpha, Beta, Gamma, and Delta variant strains. Individual points represent triplicate signal-to-background measurements. Bars indicate mean values. Statistical discrimination between matched and mismatched targets was evaluated using threshold classification, outlier testing, and the Wilcoxon rank-sum test. Several assays, including D614G, demonstrated robust discrimination between variant and wild-type sequences, whereas others exhibited limited differentiation. These results provide proof-of-concept SNP discrimination using the ICECAP capture-based CRISPR platform. *p ≤ 0.05 by Wilcoxon Rank Sum; # p ≤ 0.05 by Outlier test

**Table 3.** Summary of fourteen SARS-CoV-2 variant assays. The outlier and Wilcoxon rank-sum test columns report results as Y (yes) or N (no). The threshold column gives the number of positive replicates divided by the total number tested.

| **Assay Type** | **Spike Protein SNP** | **Variant Associated** | **Matrix** | **Detection Method** |  |  |
|  |  |  |  | **Outlier Test** | **Wilcoxon Rank Sum** | **Threshold** |
|---|---|---|---|---|---|---|
| Mutant | P681R | Delta | Swab | N | N | 0/3 |
| Wild Type | P681R | Delta | Swab | N | N | 2/3 |
| Mutant | A570D | Alpha | Swab | Y | Y | 1/3 |
| Mutant | A701V | Beta | Swab | Y | Y | 1/3 |
| Mutant | D215G | Beta | Swab | N | N | 0/3 |
| Mutant | D614G | Alpha, Beta, Gamma, Delta | Swab | Y | Y | 3/3 |
| Mutant | D80A | Beta | Swab | N | N | 0/3 |
| Mutant | del144/145 | Alpha | Swab | Y | N | 1/3 |
| Mutant | del241/243 | Beta | Swab | Y | Y | 2/3 |
| Wild Type | del241/243 | Beta | Swab | Y | N | 1/3 |
| Mutant | P681H | Alpha | Swab | N | Y | 0/3 |
| Wild Type | P681H | Alpha | Swab | Y | N | 1/3 |
| Mutant | T19R | Delta | Swab | Y | Y | 2/3 |
| Wild Type | T716I | Alpha | Swab | N | N | 0/3 |

## DISCUSSION

CRISPR diagnostics have traditionally relied on enzymatic signal amplification through collateral cleavage. ICECAP introduces a fundamentally different approach in which CRISPR-mediated target recognition is decoupled from nuclease activity and repurposed as a programmable capture mechanism. Rather than amplifying signal through catalytic turnover, ICECAP measures target occupancy on immobilized Cas–dcrRNA complexes and does not require pre-amplification of target for detection. This distinction changes the role of the CRISPR complex from an enzyme to a molecular affinity reagent and establishes a diagnostic architecture that is mechanistically distinct from SHERLOCK, DETECTR, and other Cas12a/Cas13a-derived detection systems ^7, 8, 14–16, 18^.

ICECAP demonstrated robust analytical performance across a diverse panel of 25 bacterial, viral, fungal, and antimicrobial resistance targets. Most assays exhibited preliminary analytical sensitivity at or below 10³ copies per reaction, with several targets detected at lower inputs during analytical characterization. Variability across assays likely reflects incomplete understanding of guide design constraints for capture-based CRISPR recognition, which differ from those governing cleavage-based assays. ROC analysis demonstrated strong target-versus-matrix discrimination, and inclusivity/exclusivity studies confirmed broad target coverage with minimal off-target reactivity. Together, these results establish target capture as a viable CRISPR diagnostic mechanism and demonstrate that programmable CRISPR recognition can be leveraged for detection without reliance on collateral cleavage. Notably, these assays were developed within a common assay architecture despite spanning diverse pathogen classes and genomic targets, underscoring the programmability that has made CRISPR systems attractive diagnostic platforms.

Recent amplification-free CRISPR systems have improved sensitivity through enhanced nuclease activation and alternative signal-amplification strategies^14, 15, 18^. Despite these advances, signal generation remains dependent on collateral cleavage. ICECAP instead separates molecular recognition from signal generation by using CRISPR complexes as programmable target-capture reagents.

The significance of this approach extends beyond amplification-free detection. Since signal generation is derived from captured target molecules rather than collateral reporter cleavage, ICECAP avoids signal propagation mechanisms that can produce saturation effects, constrain multiplexing, and complicate quantitative interpretation^12, 13^. The resulting platform more closely resembles affinity-capture technologies such as nucleic acid hybridization arrays, multiplex bead-based assays, and immunoassays, in which signal generation is linked to analyte capture rather than enzymatic turnover^20–22^. ICECAP extends this paradigm by replacing conventional hybridization probes or antibodies with programmable CRISPR-based recognition complexes while retaining the programmability and rapid assay development advantages of CRISPR systems.

Multiple groups have demonstrated immobilized CRISPR recognition systems using dCas9 and solid-state sensors, capture assays, split-reporter systems or signal-transduction platforms^23–26^. However, such approaches relied on dCas9 architectures and external reporting mechanisms or remained dependent on upstream amplification and secondary signal amplification chemistries. In contrast, ICECAP employs inactive Cas13-dcrRNA complexes directly as a target-capture chemistry and is therefore mechanistically distinct from these approaches.

Although multiplexing was not directly evaluated, ICECAP localizes target recognition to immobilized capture complexes and avoids the diffusible collateral-cleavage signals that complicate multiplexed analysis in conventional CRISPR diagnostics. This architecture is compatible with bead-based, array-based, and spatially encoded approaches and may facilitate future multiplexed detection. Recent studies have demonstrated that physical compartmentalization can expand CRISPR multiplexing capacity^27–29^. Future work should directly evaluate multiplex performance, assay density, and cross-talk.

Elsewhere, we described a programmable workflow that develops CRISPR crRNA detection assays projected to enable sequence-to-detection assay generation in approximately one week^30^. ICECAP is well-situated for an assay-on-demand workflow in response to emerging pathogens and pandemic and biothreat response. Future work should focus on developing ICECAP into a fieldable format to fit this need.

The SNP-discrimination experiments further highlight both the promise and current limitations of binding-based CRISPR detection. Several guide designs successfully distinguished variant and wild-type sequences, including robust detection of the D614G substitution, while other targets showed little discrimination. These findings are consistent with prior observations that mismatch tolerance within CRISPR guide-target duplexes is highly position dependent and influenced by local sequence context^19, 31^. Future studies should evaluate catalytically inactive Cas proteins as an alternative to mismatch-engineered dcrRNAs, which may provide greater control of target recognition and improve SNP discrimination performance.

Our study had several limitations. First, assay performance varied considerably across targets, indicating that guide design rules remain incompletely defined for capture-based CRISPR detection. Second, all experiments were conducted using contrived matrices rather than prospectively collected clinical specimens. Third, true limits of detection were not established using conventional hit-rate analyses across multiple low-copy concentrations. Fourth, multiplexed detection, one of the primary anticipated advantages of ICECAP, was not directly demonstrated. Addressing these limitations represents an important priority for future development and translation.

## CONCLUSION

ICECAP establishes a capture-based CRISPR diagnostic architecture in which target recognition is separated from nuclease activity and repurposed for programmable target capture. Across a diverse panel of pathogens and antimicrobial resistance targets, the platform demonstrated robust analytical performance and proof-of-concept SNP discrimination. By expanding CRISPR diagnostics beyond cleavage-dependent signal generation, ICECAP introduces a new framework for future development of quantitative and multiplexed molecular detection systems.

## MATERIALS AND METHODS

### Study Overview

ICECAP assay evaluation was conducted in three phases: (i) dynamic range characterization across serial target dilutions; (ii) analytical sensitivity and specificity evaluation using fixed target concentrations and matrix controls; and (iii) inclusivity, exclusivity, control assay, and SNP discrimination studies. Dynamic range studies were used to characterize signal behavior independent of thresholding, whereas diagnostic performance studies utilized a common positivity threshold established by ROC analysis.

### Target Organisms and Nucleic Acid Materials

The targets, strains, and source information used in the study are shown in Supplement 7. For targets that were difficult to acquire, or where there were restrictions on their use (e.g. required handling in a high containment laboratory), synthetic sequences were purchased from Integrated DNA Technologies (IDT; see Supplement 8).

### Nucleic Acid Extraction of Stocks

Nucleic acid extraction was performed using the Qiagen DNeasy Blood and Tissue kit for bacteria or fungi, per protocol instructions. In general, 200 µL of stock volume was extracted and eluted twice, once with 100 µL and once with 200 µL (300 µL total volume obtained). RNA viruses were extracted per Norgen Total RNA Purification Kit, per protocol instructions. In general, 100 µL of stock volume was extracted and eluted twice, each with 50 µL (100 µL total volume obtained).

### Target Quantitation

Eluates and stocks utilized in the study were quantitated via the Bio-Rad QX200 Droplet Digital PCR system with predesigned TaqMan microbe detection assays (ThermoFisher A50137, A39420, A41333) or oligonucleotide primer and probe sets from Integrated DNA Technologies (IDT). RNA and DNA targets were amplified with Bio-Rad One-Step RT-ddPCR Advanced Kit for Probes (catalog # 1864021) and ddPCR Supermix for Probes-No dUTP (catalog # 1863023), respectively. Samples were prepared and tested according to the Bio-Rad QX200 manual and subjected to droplet generation, thermal cycling, and analysis via the droplet reader. The droplet reader copies/µL results were used to calculate copies/µL for the eluates and stocks. In adherence to the Bio-Rad manual, reader results were determined negative if less than 0.5 copies/µL.

### Assay Design, Bioinformatic Analysis, and Generation of Deactivating crRNAs

Detection targets were selected to represent pathogens and antimicrobial resistance markers of clinical, public health, biodefense, and biosurveillance importance. Target selection was guided by literature review and evaluation of currently available molecular diagnostic assays. For each target, genomic regions were identified based on published evidence supporting species-, subspecies-, subtype-, or gene-specific detection.

Reference genome sequences representing target diversity were collected from publicly available databases. Candidate target regions were evaluated for conservation among intended target organisms and divergence from non-target organisms. Bioinformatic analyses included assessment of sequence conservation, predicted secondary structure, and potential off-target homology.

Selected target regions were provided to Mammoth Biosciences for guide RNA design. Using their proprietary workflow, Mammoth Biosciences generated three candidate crRNAs per target. Candidate guides underwent bioinformatic quality review, including assessment of target specificity and predicted secondary structure, prior to synthesis. Synthesized crRNAs were then screened experimentally using a solution-phase collateral cleavage assay. Based on analytical performance, the highest-performing crRNA for each target was selected for conversion into a deactivating CRISPR RNA (dcrRNA).

To generate dcrRNAs, the selected crRNA sequence was modified by introducing defined mismatches within the target-recognition region. Based on previous studies demonstrating separation of target recognition from nuclease activity in Cas13 systems, nucleotides corresponding to positions 5-8 of the spacer sequence were altered to disrupt target cleavage while maintaining target binding affinity. This mismatch-engineering strategy produced Cas-dcrRNA complexes that retained sequence-specific target recognition but lacked nuclease activity, allowing captured nucleic acid to remain bound for subsequent detection. BLAST was used to ensure no relevant off-target binding for the created dcrRNA. crRNA folding structure was assessed with RNAfold to ensure changing the 5-8 spacer sequences didn’t affect guide folding. Finally, the bimolecular secondary structure was checked using RNAstructure (University of Rochester) to ensure the dcrRNA formed a bubble at positions 5-8. The resulting dcrRNA sequences were synthesized and utilized in the ICECAP assay workflow described below. Complete dcrRNA sequences are provided in Supplement 2.

### crRNA Screening

We utilized a solution-based assay according to a protocol as described previously ^32^. Briefly, guide RNA is first complexed with Cas13 enzyme (CasM.26, provided by Mammoth Biosciences) by incubating for 30 minutes at 37°C in MBuffer solution (buffer provided by Mammoth Biosciences). After incubation, a single-stranded reporter molecule is added to the guide RNA/Cas enzyme complex, and the complexing solution is added to appropriate wells of a 384-well plate on ice. After addition of target, the fluorescent signal is measured at 37°C for up to two hours using a fluorometer. Candidate crRNAs were ranked according to highest reaction rate, or delta RFU over time. If more than one crRNA had a highly favorable response, both were tested in a solution-based dynamic range experiment, and the most sensitive crRNA was chosen. The highest-performing guide that passed both the BLAST and secondary structure quality control check was selected for conversion into a dcrRNA.

### Creation of Contrived Samples

Extracted nucleic acid was spiked into extracted human matrix with MS2 RNA to approximate extracted clinical specimens. Total extracted matrix amounted to 30 ng per reaction. The artificial nasal matrix consisted of the following: 2.5% porcine mucin (Sigma Aldrich), 1% v/v human whole blood (BioIVT), 0.85% NaCl (Sigma Aldrich), 15% glycerol (Sigma Aldrich) in 1X PBS solution (Sigma Aldrich).

### ICECAP Assay Workflow

To perform the assay, biotinylated dcrRNA is first immobilized to a streptavidin surface. After immobilization, the plate is blocked with Superblock (TBS, ThermoFisher). Next, the dcrRNA is complexed with Cas13 enzyme (CasM.26, provided by Mammoth Biosciences) by incubating for 30 minutes at 37°C in MBuffer (Mammoth Biosciences). After incubation, target labeled with fluorophore is added to the system, where it binds to respective immobilized dcrRNA in a 30-minute incubation. For labeling, the target is first heated at 65°C for 10 minutes to reduce secondary structure and then labeled with the Mirus Label IT Cy3 kit (Mirus Bio) for three hours at a 1X dilution at 37°C, followed by a column spin per kit instructions. After the target is immobilized, it is incubated with a murine anti-cyanine antibody (Santa Cruz anti-Cyanine Antibody C-2) for one hour at room temperature. Following primary antibody addition, an anti-mouse quantum dot (Invitrogen Donkey anti-Mouse IgG (H+L) Secondary Antibody, Qdot™ 625) is incubated for one hour at room temperature. After incubation, quantum dots are removed, and the immobilized assay is measured by fluorescence with excitation/emission at 305/625 nm. Between all assay steps, washes were performed with 1X TBS with RNase inhibitor (New England Biolabs) added.

### Dynamic Range Evaluation

The dynamic range evaluation was designed as a signal characterization study rather than a formal determination of the limit of detection (LoD). Assays were tested across six 10-fold dilutions of target extract spiked into extracted artificial nasal matrix (see Creation of Contrived Samples, above) and run in triplicate as described in the ICECAP assay workflow (above). Signal-to-background was determined by normalizing the fluorescent signal to the mean of the buffer-only control. Before a positivity threshold was established, the Wilcoxon rank-sum test was used to identify the lowest tested concentration at which the signal differed significantly from the buffer-only control (see Statistical Analysis).

### Analytical Sensitivity and Specificity Study Design

Twelve replicate samples for target and matrix-only control (spiked into artificial nasal matrix) were run over either two or three days, for a total of 24 or 36 replicates per assay (48 or 72 total samples run per assay). Target concentration was at 1,000 copies/sample, except for Orthopoxvirus, which was at 10,000 copies/sample. ICECAP was run as described above. Signal-to-background was determined by normalizing the fluorescent signal to the mean of the buffer-only control. For threshold determination and ROC analysis, data across the separate days were pooled and then analyzed as described below.

### Inclusivity and Exclusivity Testing

The 10 multi-target assays were evaluated for inclusivity and exclusivity. For inclusivity, clinically relevant and commercially available species of each genus were tested at 5000 total copies in triplicate. For exclusivity, each assay was tested against one of four exclusivity mixes, with each off target in each mix at 5000 copies. Each exclusivity mix was designed to include a variety of organisms that would be most relevant for the target assay; to accomplish this, two viral exclusivity mixes and two bacterial exclusivity mixes were prepared using in-house extracted material. Each viral exclusivity mix included at least one enveloped virus. Each bacterial exclusivity mix included at least one gram-negative and one gram-positive strain. All exclusivity mixes included the process control, MS2. Exclusivity mixes were chosen as follows: viral and bacterial targets were challenged with the corresponding exclusivity group which did not include any inclusivity strains. Orthopoxvirus was challenged with the viral exclusivity mix (with RNA viruses) despite being a DNA virus because we determined the viral off targets to be more clinically relevant. ICECAP was performed as described above, and data was analyzed using the established threshold.

### Control Assay Verification

To verify assay controls for future panel implementation, an internal control assay targeting human 18S ribosomal RNA and a process control assay targeting bacteriophage MS2 were designed and evaluated. Human 18S was selected to verify successful recovery of human nucleic acids from clinical specimens, while MS2 was selected as an exogenous process control to monitor assay performance and sample processing.

For human 18S testing, nucleic acid extracted from human matrix was serially diluted and tested in triplicate using the ICECAP workflow described above. For MS2 testing, purified MS2 RNA was diluted across a series of target concentrations and tested in triplicate. All samples were prepared in extracted matrix and analyzed using the standard ICECAP workflow. Dynamic range was evaluated using mean signal-to-background ratios, and detection rates were determined using the established positivity threshold.

### Variant and SNP Discrimination Studies

To evaluate the ability of ICECAP to discriminate single nucleotide polymorphisms (SNPs), fourteen assays targeting mutations within the SARS-CoV-2 spike gene were designed. Assays targeted variant-associated substitutions and deletions present in Alpha, Beta, Gamma, and Delta variants. Ten assays were designed to detect mutant sequences, while four assays were designed to detect corresponding wild-type sequences.

Guide RNAs were designed to position the SNP or deletion within the target-binding region of the dcrRNA. The SNP was typically designed to reside in position 3 of the dcrRNA spacer sequence for maximum effect.

Testing was performed using SARS-CoV-2 strains representing wild-type (WA1/2020) and Alpha, Beta, Gamma, and Delta variants (Supplemental Table 7). Target nucleic acids were extracted, quantified, and tested using the standard ICECAP workflow described above.

For each assay, the intended target strain was considered the on-target sample and the corresponding alternative strain served as the off-target comparator. Results were analyzed as described in the Statistical Analysis section.

### Statistical Analysis

All statistical analyses were performed using GraphPad Prism version 11.0.0, except for Outlier analysis which was performed in Python 3.9 using the Pandas and NumPy libraries.

#### Signal-to-background calculations

Raw fluorescence measurements were normalized to the mean fluorescence of buffer-only control wells and reported as signal-to-background (S:B) ratios according to the following equation:

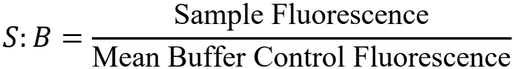

Signal-to-background values were used for all downstream analyses.

#### Dynamic range analysis

Dynamic range studies were conducted as the first stage of the analytical evaluation framework. At each target concentration, ICECAP signal was compared with buffer-only controls using a two-tailed Wilcoxon rank-sum test. Statistical significance was defined as *p* ≤ 0.05. Before a positivity threshold was established, the lowest tested concentration showing statistically significant separation from buffer controls was reported as a measure of signal separation. Formal limits of detection were not established.

#### Analytical sensitivity and specificity analysis

Analytical sensitivity and specificity studies were conducted using pooled data collected across multiple testing days. Target and matrix-only replicates were analyzed independently for each assay.

Receiver operating characteristic (ROC) curves were generated to evaluate assay discrimination between target-containing and matrix-only samples. The area under the ROC curve (AUC) was calculated for each assay as a measure of overall classification performance. We used the pooled data to derive assay-specific thresholds from the ROC curves and to compare analytical sensitivity and specificity at two candidate thresholds: 1.45 and 1.5. We selected 1.5 as the common threshold because it maintained approximately 95% specificity across the panel.

We applied the same positivity threshold to every assay: a signal-to-background ratio of 1.5 or greater was classified as positive, and a ratio below 1.5 was classified as negative.

Sensitivity and specificity were calculated as:

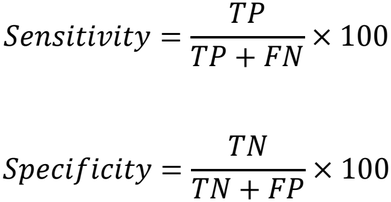

where TP represents true positives, TN true negatives, FP false positives, and FN false negatives.

#### Inclusivity and exclusivity analysis

Inclusivity and exclusivity studies were analyzed using the established global threshold. Detection rates for each organism were reported as the number of positive replicates divided by the total number tested. Inclusivity was assessed using members of the intended target group, while exclusivity was assessed using non-target organisms selected to evaluate potential cross-reactivity.

#### Variant discrimination analysis

Variant discrimination studies were evaluated using three methods. First, assay performance was assessed relative to the global positivity threshold. Second, signal distributions from target and off-target samples were compared using the Wilcoxon rank-sum test. Third, outlier analysis was performed to determine whether target measurements could be differentiated from off-target measurements.

#### Outlier analysis

Outlier analysis was performed using the interquartile range (IQR) method. For each dataset, the IQR was calculated as the difference between the 75th percentile (Q3) and the 25th percentile (Q1). Lower and upper outlier thresholds were then defined as Q1 − 1.5 × IQR and Q3 + 1.5 × IQR, respectively. Measurements falling outside these thresholds were classified as outliers. The presence of outliers was evaluated to determine whether target sample measurements could be distinguished from off-target sample measurements.

## ACKNOWLEDGEMENTS

Support from the DARPA Biological Technologies Office as part of the Detect It with Gene Editing Technologies (DIGET) program funded under the Naval Information Warfare Center contract N66001-21-C-4048 which is awarded to MRIGlobal. Approved for Public Release, Distribution Unlimited. The authors thank Craig Willis, Pamela Winegar, Landon Adebiyi, and Sarah Pope for programmatic support, Garrett Dalton for graphic support and Mammoth Biosciences for Cas enzymes, reagents and crRNA design support.

## COMPETING INTERESTS

J. Lucas, C. Smith, and R. Winegar are named inventors on the pending patent application, "Immobilized CRISPR Enriches Captured Target Pathogens (ICECAP) Assay Chemistry Key Differentiators" (U.S. Patent Application No. 18/736,480; International Publication No. WO2024/254359A2), assigned to MRIGlobal. The patent application relates to technologies described in this manuscript. The remaining authors declare no competing interests.

## AUTHOR CONTRIBUTIONS

Conceptualization: R.W. and J.L. Methodology: C.S., R.M., R.W., and J.L. Investigation: C.S., E.J., T.S., and R.H. Data curation: C.S. and J.L. Formal analysis: R.M. and J.L. Validation: C.S. and J.L. Visualization: J.L. Resources: C.S., E.J., T.S., R.H., and J.L. Writing, original draft: C.S., E.J., R.H., R.M., and J.L. Writing, review and editing: E.J. and R.H. Funding acquisition: R.W. and J.L. Supervision: R.W. and J.L. Project administration: J.L. All authors reviewed and approved the final manuscript.

## DISCLAIMER

The views, opinions and/or findings expressed are those of the authors and should not be interpreted as representing the official views or policies of the Department of Defense or the U.S. Government.

## DATA AVAILABILITY

The data supporting the findings of this study are available from the corresponding author upon reasonable request.

