## Supplementary Information for "ICECAP: A capture-based CRISPR diagnostic platform that decouples target recognition from nuclease activity"

[1]MRIGlobal, Gaithersburg, Maryland, 20878, USA
[2]MRIGlobal, Kansas City, Missouri, 64110, USA
*Corresponding author, jllucas@gmail.com


### Contents


Supplementary Table 1. ICECAP assay panel and target characteristics.

Supplementary Table 2. Sequences of deactivating CRISPR RNAs (dcrRNAs) used in this study

Supplementary Table 3. Summary of dynamic range studies and preliminary limits of detection.

Supplementary Figure 4. Receiver operating characteristic curves for individual ICECAP assays

Supplementary Table 5. Day-to-day sensitivity and specificity of ICECAP assays.

Supplementary Table 6. Organisms included in inclusivity and exclusivity testing panels.

Supplementary Table 7. Organisms, strains, and source materials used in this study.

Supplementary Table 8. Synthetic nucleic acid targets used in ICECAP evaluation.

| Assay Name | Category | Public health importance | Assay type | No. of gRNAs pooled |
|---|---|---|---|---|
| *Acinetobacter spp.* | Gram negative bacteria | Causes multidrug-resistant hospital infections | Genus | 2 |
| *Actinomyces spp.* | Gram positive bacteria | Chronic abscess-forming infections | Genus | 1 |
| *Bordetella holmesii* | Gram negative bacteria | Respiratory infections, misdiagnosed as pertussis | Species | 1 |
| *Chlamydia pneumoniae* | Gram negative bacteria | Common cause of pneumonia | Species | 1 |
| Cryptococcus spp. | Fungus | Opportunistic fungal meningitis | Genus | 1 |
| CTX-M-1 | Antimicrobial resistance marker | ESBL gene, antibiotic resistance | Gene | 1 |
| CTX-M-2 | Antimicrobial resistance marker | ESBL gene, antibiotic resistance | Gene | 1 |
| CTX-M-9 | Antimicrobial resistance marker | ESBL gene, antibiotic resistance | Gene | 1 |
| *Enterobacter cloacae* complex | Gram negative bacteria | Hospital-acquired infections, resistant strains | Complex | 5 |
| *Enterobacter cloacae* subsp. *cloacae* | Gram negative bacteria | Opportunistic infections | Subspecies | 1 |
| *Francisella tularensis* | Gram negative bacteria | Causes tularemia | Species | 1 |
| hCoV NL63 | RNA virus | Mild respiratory illness | Species | 1 |
| hCoV OC43 | RNA virus | Common cold virus | Species | 1 |
| Human metapneumovirus | RNA virus | Respiratory infections in children | Species | 1 |
| Human Rhinovirus/Enterovirus | RNA virus | Common cold, viral meningitis | Genus | 6 |
| Influenza A | RNA virus | Seasonal flu, pandemics | Subtype | 1 |
| Influenza A N6 | RNA virus | Avian influenza subtype | Subtype | 1 |
| Influenza A N8 | RNA virus | Avian influenza subtype | Subtype | 1 |
| Influenza B | RNA virus | Seasonal flu | Species | 1 |
| *Mycobacterium tuberculosis* | Acid-fast bacteria | Causes tuberculosis | Species | 1 |
| Orthopoxvirus | DNA virus | Includes smallpox, Mpox, Vaccinia | Genus | 1 |
| Respiratory Syncytial Virus | RNA virus | Severe respiratory infections in infants | Species | 1 |
| Sarbecovirus | RNA virus | Includes SARS-CoV, SARS-CoV-2 | Subgenus | 1 |
| SARS-CoV-2 | RNA virus | COVID-19 pandemic virus | Species | 1 |
| *Yersinia pestis* | Gram negative bacteria | Causes plague | Species | 1 |

**Supplementary Table 1. ICECAP assay panel and target characteristics.**
The ICECAP panel consisted of 25 pathogen and antimicrobial resistance targets spanning Gram-positive bacteria, Gram-negative bacteria, acid-fast bacteria, fungi, DNA viruses, RNA viruses, and antimicrobial resistance genes. Assays were designed at genus, species, subspecies, subtype, and gene levels to evaluate performance across diverse taxonomic scopes.

| Assay | crRNA target | **d-crRNA Sequence** |
|---|---|---|
| *Acinetobacter spp.* | *Acinetobacter spp. 1* | GCCACCCCAAAAAUGAAGGGGACUAAAACACAAUAAGAUACAGUUUGAAG |
| | *Acinetobacter spp. 2* | GCCACCCCAAAAAUGAAGGGGACUAAAACAAGUGAACACCGUGCGAUUCU |
| | *Actinomyces spp. 3* | GCCACCCCAAAAAUGAAGGGGACUAAAACAACCUCAAACCCAACGUUUAC |
| *Actinomyces spp.* | *Actinomyces spp.* | GCCACCCCAAAAAUGAAGGGGACUAAAACAACCUCAAACCCAACGUUUAC |
| *B. holmesii* | *B. holmesii* | GCCACCCCAAAAAUGAAGGGGACUAAAACAUACAAUCAACACACCCGCAG |
| *C. pneumoniae* | *C. pneumoniae* | GCCACCCCAAAAAUGAAGGGGACUAAAACAUGGCCACUUGAUUCUCGAUU |
| *Cryptococcus spp.* | *Cryptococcus spp.* | GCCACCCCAAAAAUGAAGGGGACUAAAACAUAAGAACUGCCGACGUCCUU |
| CTX-M 1 | CTX-M 1 | GCCACCCCAAAAAUGAAGGGGACUAAAACAAGUGCAUACACGCGGAUCGC |
| CTX-M 2 | CTX-M 2 | GCCACCCCAAAAAUGAAGGGGACUAAAACAUUUCUAACUCUGCGCCAUCG |
| CTX-M 9 | CTX-M 9 | GCCACCCCAAAAAUGAAGGGGACUAAAACACCACCUAAUCGGUAAGCCGG |
| *Enterobacter cloacae* complex | *Enterobacter kobei* | GCCACCCCAAAAAUGAAGGGGACUAAAACAAGUCUUAUAAGAAUUUUUUG |
| | *Enterobacter cloacae* subsp. *cloacae* | GCCACCCCAAAAAUGAAGGGGACUAAAACAAGCUGAACUAACAGCUGCUU |
| | *Enterobacter cloacae* complex 1 | GCCACCCCAAAAAUGAAGGGGACUAAAACAAGCUGUGAUGCAGUUCUUUC |
| | *Enterobacter cloacae* complex 2 | GCCACCCCAAAAAUGAAGGGGACUAAAACAAACUAAGAUGCAGCUCUUUC |
| | *Enterobacter cloacae* complex 3 | GCCACCCCAAAAAUGAAGGGGACUAAAACAAGUCAGGAGCGGCCUUCACA |
| *Enterobacter cloacae* subsp. *cloacae* | *Enterobacter cloacae* subsp. *cloacae* | GCCACCCCAAAAAUGAAGGGGACUAAAACAAGCUGAACUAACAGCUGCUU |
| *Francisella tularensis* | *Francisella tularensis* | GCCACCCCAAAAAUGAAGGGGACUAAAACAACGGGAUGCAUUGUUACGAC |
| Human Coronavirus NL63 | hCoV NL63 | GCCACCCCAAAAAUGAAGGGGACUAAAACAGAACCAAAUUCCAACGAGGU |
| Human Coronavirus OC43 | hCoV OC43 | GCCACCCCAAAAAUGAAGGGGACUAAAACAACCGGAACUUAUAGCGGCAA |
| Human metapneumovirus | Human metapneumovirus | GCCACCCCAAAAAUGAAGGGGACUAAAACAUAACUACCAAAGAUGUGAUG |
| Human Rhinovirus/Enterovirus | Human Rhinovirus/Enterovirus- EN71 | GCCACCCCAAAAAUGAAGGGGACUAAAACAUAGUGCCAUCCGCUGCAGAG |
| | Human Rhinovirus/Enterovirus- ENA | GCCACCCCAAAAAUGAAGGGGACUAAAACAACGGUGUGCCAAAGUAGUCG |
| | Human Rhinovirus/Enterovirus- ENB | GCCACCCCAAAAAUGAAGGGGACUAAAACACCAACCACGUCGGUUCCGCU |
| | Human Rhinovirus/Enterovirus- ENC | GCCACCCCAAAAAUGAAGGGGACUAAAACAAGGAUUGUCGGACACCCAAA |
| | Human Rhinovirus/Enterovirus- END | GCCACCCCAAAAAUGAAGGGGACUAAAACAACGGUGUGCCAAAGUAGUCG |
| | Human Rhinovirus/Enterovirus- RV | GCCACCCCAAAAAUGAAGGGGACUAAAACAACACCCUGACCCAAAGUAGU |
| Influenza A | Influenza A | GCCACCCCAAAAAUGAAGGGGACUAAAACACUUCAUUGCGAGGUCGAAAC |

| Assay | crRNA target | **d-crRNA Sequence** |
| --- | --- | --- |
| Influenza A-N6 | Influenza A-N6 | GCCACCCCAAAAAUGAAGGGGACUAAAACAAUGAACUACCACACAAGCAA |
| Influenza A-N8 | Influenza A-N8 | GCCACCCCAAAAAUGAAGGGGACUAAAACAAUGACAAAAAAUCAGAAAAU |
| Influenza B | Influenza B | GCCACCCCAAAAAUGAAGGGGACUAAAACAACAUACCCUGAAAUGAAGGA |
| *Mycobacterium tuberculosis* | *Mycobacterium tuberculosis* | GCCACCCCAAAAAUGAAGGGGACUAAAACAAGCCAACCGUUCGACCGGCG |
| Orthopoxvirus | Orthopoxvirus | GCCACCCCAAAAAUGAAGGGGACUAAAACAUAUGAGAUUAGUCGAUUCAC |
| Respiratory Syncytial Virus | RSV | GCCACCCCAAAAAUGAAGGGGACUAAAACAAUCCUAACGACCUCUCAAGA |
| Sarbecovirus | Sarbecovirus subgenus | GCCACCCCAAAAAUGAAGGGGACUAAAACAAGUAAAACCACAAUCGAAGC |
| SARS-CoV-2 | SARS-CoV-2 | GCCACCCCAAAAAUGAAGGGGACUAAAACAGUCUAACGCAGCAUGAACUC |
| SARS2 Alpha, A570D, Mut | SARS2 Alpha, A570D, Mut | GCCACCCCAAAAAUGAAGGGGACUAAAACACAUCCCACUCUCUGCCAAAU |
| SARS2 Beta, A701V, Mut | SARS2 Beta, A701V, Mut | GCCACCCCAAAAAUGAAGGGGACUAAAACACUACCGGAAGUGACAUAGUG |
| SARS2 Beta, D215G, Mut | SARS2 Beta, D215G, Mut | GCCACCCCAAAAAUGAAGGGGACUAAAACAGACCCUUGACUAAAUUAAUA |
| SARS2 Alpha, Beta, Gamma, Delta, D614G Mut | SARS2 Alpha, Beta, Gamma, Delta, D614G Mut | GCCACCCCAAAAAUGAAGGGGACUAAAACACACCACCUUAAAGAACAGCA |
| SARS2 Beta, D80A Mut | SARS2 Beta, D80A Mut | GCCACCCCAAAAAUGAAGGGGACUAAAACAUAGCCUUGCUCUUAGUACCA |
| SARS2 Alpha, del144/145, Mut | SARS2 Alpha, del144/145, Mut | GCCACCCCAAAAAUGAAGGGGACUAAAACAGUAAUGUACCAAAAAUGGAU |
| SARS2 Beta, del241/243, Mut | SARS2 Beta, del241/243, Mut | GCCACCCCAAAAAUGAAGGGGACUAAAACAGUUUAGCGCCUAGUGAUGUU |
| SARS2 Beta, del241/243, WT | SARS2 Beta, del241/243, WT | GCCACCCCAAAAAUGAAGGGGACUAAAACAGCAACCGUAGUUUGAAACCU |
| SARS2 Alpha, P681H, MUT | SARS2 Alpha, P681H, MUT | GCCACCCCAAAAAUGAAGGGGACUAAAACAGAUGCCUUUUAGUCUGAGUC |
| SARS2 Alpha, P681H, WT | SARS2 Alpha, P681H, WT | GCCACCCCAAAAAUGAAGGGGACUAAAACAGAGGCCUUUUAGUCUGAGUC |
| SARS2 Delta, T19R, Mut | SARS2 Delta, T19R, Mut | GCCACCCCAAAAAUGAAGGGGACUAAAACAUUCUCGCUUUAACACACUGA |
| SARS2 Alpha, T716I, WT | SARS2 Alpha, T716I, WT | GCCACCCCAAAAAUGAAGGGGACUAAAACAUUGUCACCAUGGCAAUAGAG |
| *Yersinia pestis* | *Yersinia pestis* | GCCACCCCAAAAAUGAAGGGGACUAAAACAUGGUAUCUUACGGUUACGGU |

**Supplementary Table 2. Sequences of deactivating CRISPR RNAs (dcrRNAs) used in this study.** Target-specific dcrRNAs were generated from active crRNAs by introducing mismatches within the protospacer region to abolish nuclease activity while maintaining target-binding capability. All dcrRNA sequences used for ICECAP assay development and evaluation are listed.

| Assay | Species | Strain | Preliminary LoD (genomic equivalents) | S:B ± StDev |
|---|---|---|---|---|
| *Acinetobacter spp.* | *Acinetobacter calcoaceticus* | 46 | 1,000 | 6.1 ± 2.43 |
| *Actinomyces spp.* | *Actinomyces israelii* | F0345 | 1,000 | 5.5 ± 2.91 |
| *Bordetella holmesii* | *Bordetella holmesii* | Weyant et al. CDC F5101 [CDC 84-013939] | 1,000 | 1.9 ± 0.13 |
| *Chlamydia pneumoniae* | *Chlamydia pneumoniae* | AR-39 | 1,000 | 1.7 ± 0.12 |
| Cryptococcus spp. | *Cryptococcus neoformans* | NIH306 | 1,000 | 3.4 ± 0.43 |
| CTX-M-1 | *Klebsiella pneumoniae* | CDC 148 | 10 | 3.5 ± 1.58 |
| CTX-M-2 | *Klebsiella pneumoniae* | CDC 107 | 100 | 2.5 ± 0.8 |
| CTX-M-9 | *Escherichia coli* | CDC 13 | 10 | 5.1 ± 1.01 |
| *Enterobacter cloacae* complex | *Enterobacter cloacae subsp. cloacae* | CDC 442-68 | 1,000 | 2.1 ± 1.05 |
| *Enterobacter cloacae subsp. cloacae* | *Enterobacter cloacae* subsp. *cloacae* | CDC 442-68 | 100 | 1.6 ± 0.07 |
| *Francisella tularensis* | *Francisella tularensis* subsp. *holarctica* | CDC LVS | 10 | 2.7 ± 1.64 |
| hCoV NL63 | hCoV NL63 | N/A | 10 | 4.2 ± 0.58 |
| hCoV OC43 | hCoV OC43 | N/A | 10 | 2.6 ± 0.77 |
| Human metapneumovirus | Human metapneumovirus | TN/83-1211 | 10 | 3.7 ± 0.87 |
| Human Rhinovirus/Enterovirus | Rhinovirus 39 | 209 | 10 | 3.1 ± 0.82 |
| Influenza A | Influenza A, H1N1 | A/Puerto Rico/8/34 | 1,000 | 2.4 ± 0.35 |
| Influenza A N6 | Influenza A, H4N6 | A/red knot/Delaware/541/1988 | 1,000 | 2.2 ± 0.19 |
| Influenza A N8 | Influenza A, H3N8 | A/duck/Chabarovsk/1610/1972 | 10 | 2.6 ± 0.42 |
| Influenza B | Influenza B, Victoria | B/Texas/26/2008 | 10 | 6.5 ± 0.5 |
| *Mycobacterium tuberculosis* | *Mycobacterium tuberculosis* | H37Ra | 1,000 | 2.8 ± 0.39 |
| Orthopoxvirus | Vaccinia virus | Modified Vaccinia Ankara (MVA) | 10,000 | 2.4 ± 0.77 |
| Respiratory Syncytial Virus | RSV-A | A2 | 10 | 4.7 ± 1.04 |
| Sarbecovirus | SARS-CoV-2 | 19/USA/PHC658/2021 B.1.617.2 (Delta) | 10 | 5.2 ± 1.81 |
| SARS-CoV-2 | SARS-CoV-2 | 19/USA/PHC658/2021 B.1.617.2 (Delta) | 10 | 4.2 ± 1.04 |
| *Yersinia pestis* | *Yersinia pestis* | A1122 | 10 | 3.7 ± 0.53 |

**Supplementary Table 3. Summary of dynamic range studies and preliminary limits of detection.** For each assay, the target organism, strain, preliminary limit of detection, and signal-to-background ratio observed at the preliminary limit of detection are reported. Preliminary limits of detection were defined as the lowest concentration demonstrating statistical separation from matrix controls during first-stage analytical characterization.

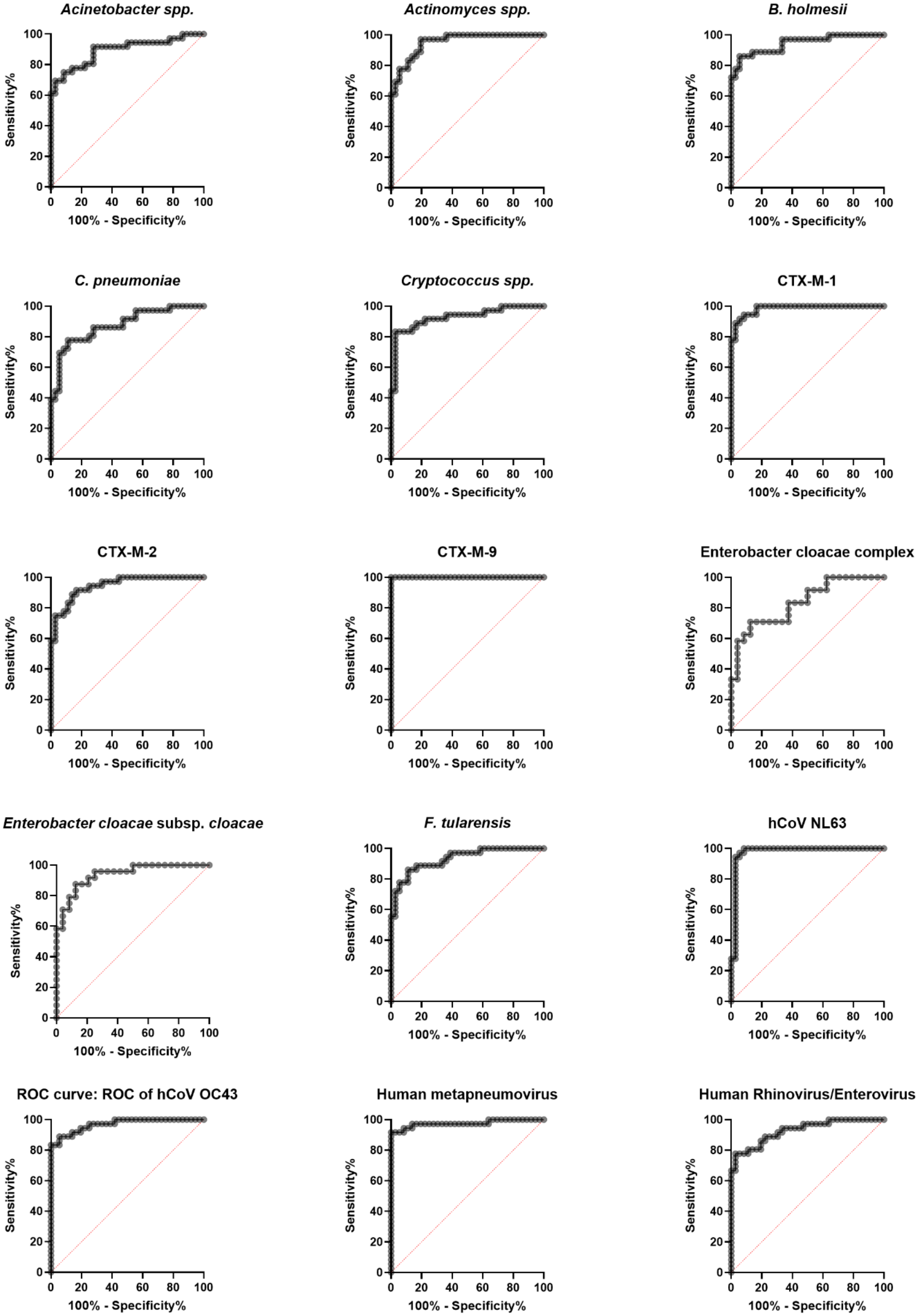

*Acinetobacter spp.*
Sensitivity%
100% - Specificity%
0 20 40 60 80 100
0 20 40 60 80 100
*Actinomyces spp.*
Sensitivity%
100% - Specificity%
0 20 40 60 80 100
0 20 40 60 80 100
*B. holmesii*
Sensitivity%
100% - Specificity%
0 20 40 60 80 100
0 20 40 60 80 100
*C. pneumoniae*
Sensitivity%
100% - Specificity%
0 20 40 60 80 100
0 20 40 60 80 100
*Cryptococcus spp.*
Sensitivity%
100% - Specificity%
0 20 40 60 80 100
0 20 40 60 80 100
CTX-M-1
Sensitivity%
100% - Specificity%
0 20 40 60 80 100
0 20 40 60 80 100
CTX-M-2
Sensitivity%
100% - Specificity%
0 20 40 60 80 100
0 20 40 60 80 100
CTX-M-9
Sensitivity%
100% - Specificity%
0 20 40 60 80 100
0 20 40 60 80 100
Enterobacter cloacae complex
Sensitivity%
100% - Specificity%
0 20 40 60 80 100
0 20 40 60 80 100
*Enterobacter cloacae* subsp. *cloacae*
Sensitivity%
100% - Specificity%
0 20 40 60 80 100
0 20 40 60 80 100
*F. tularensis*
Sensitivity%
100% - Specificity%
0 20 40 60 80 100
0 20 40 60 80 100
hCoV NL63
Sensitivity%
100% - Specificity%
0 20 40 60 80 100
0 20 40 60 80 100
ROC curve: ROC of hCoV OC43
Sensitivity%
100% - Specificity%
0 20 40 60 80 100
0 20 40 60 80 100
Human metapneumovirus
Sensitivity%
100% - Specificity%
0 20 40 60 80 100
0 20 40 60 80 100
Human Rhinovirus/Enterovirus
Sensitivity%
100% - Specificity%
0 20 40 60 80 100
0 20 40 60 80 100

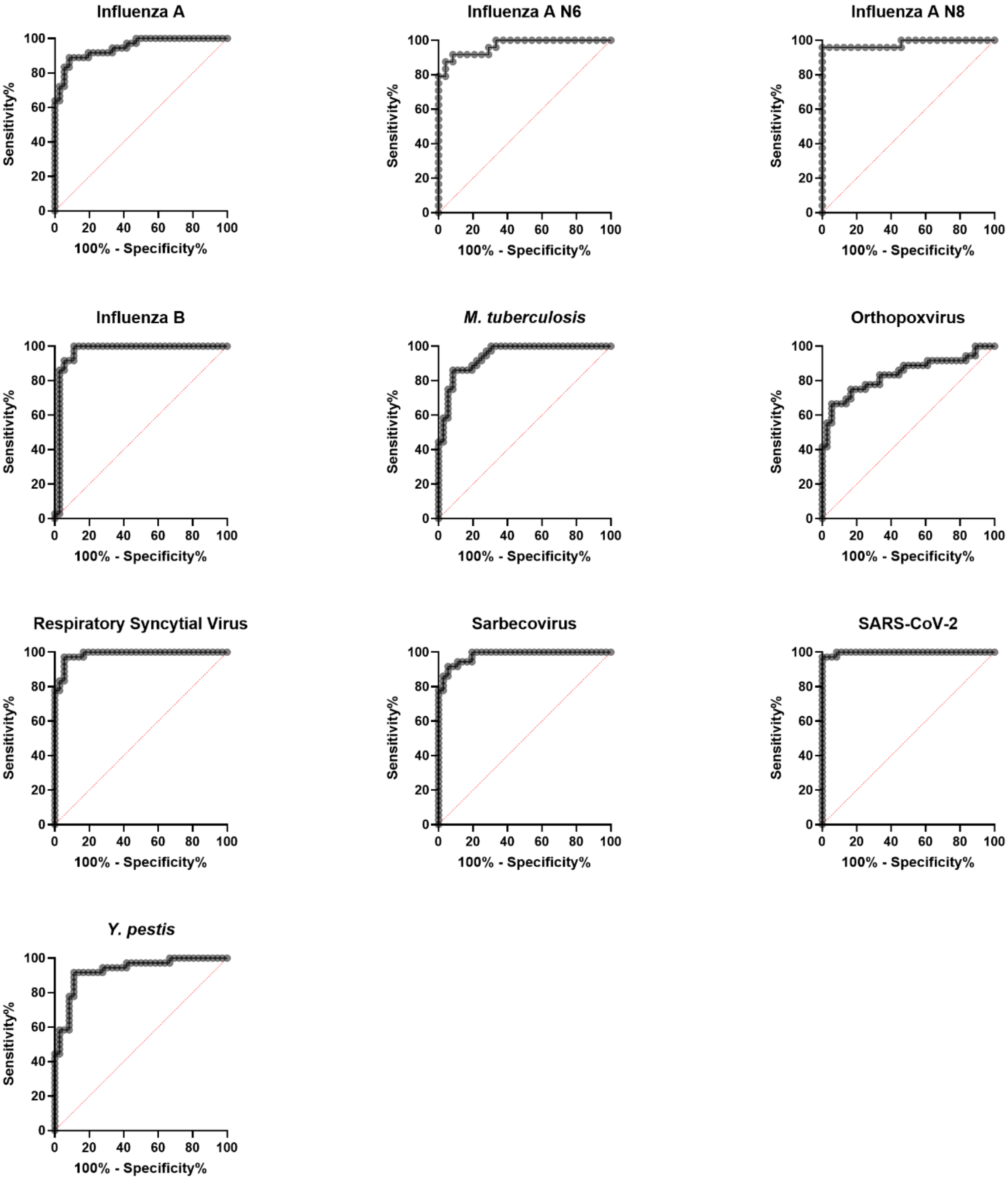


**Supplementary Figure 4. Receiver operating characteristic curves for individual ICECAP assays.** ROC curves were generated using pooled target and matrix data for each assay. Curves illustrate the tradeoff between sensitivity and specificity across potential classification thresholds. Area under the curve (AUC) values were used to quantify assay discrimination and support selection of the global positivity threshold used throughout the study.

| | Day 1 | | | | | | | Day 2 | | | | | | | Day 3 | | | | | | |
|---|---|---|---|---|---|---|---|---|---|---|---|---|---|---|---|---|---|---|---|---|---|
| **Assay** | **Sample No.** | **TP** | **TN** | **FP** | **FN** | **% Sens** | **% Spec** | **Sample No.** | **TP** | **TN** | **FP** | **FN** | **% Sens** | **% Spec** | **Sample No.** | **TP** | **TN** | **FP** | **FN** | **% Sens** | **% Spec** |
| *Acinetobacter* spp. | 24 | 7 | 12 | 0 | 5 | 58.30% | 100.00% | 24 | 5 | 12 | 0 | 7 | 41.70% | 100.00% | 24 | 9 | 12 | 0 | 3 | 75.00% | 100.00% |
| *Actinomyces* spp. | 24 | 11 | 11 | 1 | 1 | 91.70% | 91.70% | 24 | 7 | 12 | 0 | 5 | 58.30% | 100.00% | 24 | 10 | 10 | 2 | 2 | 83.30% | 83.30% |
| *Bordetella holmesii* | 24 | 8 | 12 | 0 | 4 | 66.70% | 100.00% | 24 | 10 | 11 | 1 | 2 | 83.30% | 91.70% | 24 | 8 | 12 | 0 | 4 | 66.70% | 100.00% |
| *Chlamydia pneumoniae* | 24 | 6 | 12 | 0 | 6 | 50.00% | 100.00% | 24 | 11 | 9 | 3 | 1 | 91.70% | 75.00% | 24 | 8 | 12 | 0 | 4 | 66.70% | 100.00% |
| *Cryptococcus* spp. | 24 | 9 | 11 | 1 | 3 | 75.00% | 91.70% | 24 | 10 | 12 | 0 | 2 | 83.30% | 100.00% | 24 | 8 | 12 | 0 | 4 | 66.70% | 100.00% |
| CTX-M-1 | 24 | 7 | 12 | 0 | 5 | 58.30% | 100.00% | 24 | 12 | 12 | 0 | 0 | 100.00% | 100.00% | 24 | 10 | 11 | 1 | 2 | 83.30% | 91.70% |
| CTX-M-2 | 24 | 6 | 11 | 1 | 6 | 50.00% | 91.70% | 24 | 12 | 11 | 1 | 0 | 100.00% | 91.70% | 24 | 10 | 10 | 2 | 2 | 83.30% | 83.30% |
| CTX-M-9 | 24 | 9 | 12 | 0 | 3 | 75.00% | 100.00% | 24 | 12 | 12 | 0 | 0 | 100.00% | 100.00% | 24 | 11 | 12 | 0 | 1 | 91.70% | 100.00% |
| *Enterobacter cloacae* complex | 24 | 6 | 11 | 1 | 6 | 50.00% | 91.70% | 24 | 9 | 10 | 2 | 3 | 75.00% | 83.30% | n/a | n/a | n/a | n/a | n/a | n/a | n/a |
| *Enterobacter cloacae* subsp. *cloacae* | 24 | 8 | 11 | 1 | 4 | 66.70% | 91.70% | 24 | 10 | 11 | 1 | 2 | 83.30% | 91.70% | n/a | n/a | n/a | n/a | n/a | n/a | n/a |
| *Francisella tularensis* | 24 | 11 | 11 | 1 | 1 | 91.70% | 91.70% | 24 | 8 | 11 | 1 | 4 | 66.70% | 91.70% | 24 | 8 | 12 | 0 | 4 | 66.70% | 100.00% |
| hCoV NL63 | 24 | 11 | 12 | 0 | 1 | 91.70% | 100.00% | 24 | 12 | 12 | 0 | 0 | 100.00% | 100.00% | 24 | 11 | 11 | 1 | 1 | 91.70% | 91.70% |
| hCoV OC43 | 24 | 11 | 12 | 0 | 1 | 91.70% | 100.00% | 24 | 8 | 12 | 0 | 4 | 66.70% | 100.00% | 24 | 11 | 11 | 1 | 1 | 91.70% | 91.70% |
| Human metapneumovirus | 24 | 10 | 12 | 0 | 2 | 83.30% | 100.00% | 24 | 11 | 12 | 0 | 1 | 91.70% | 100.00% | 24 | 11 | 12 | 0 | 1 | 91.70% | 100.00% |
| Human Rhinovirus/Enterovirus | 24 | 7 | 12 | 0 | 5 | 58.30% | 100.00% | 24 | 9 | 12 | 0 | 3 | 75.00% | 100.00% | 24 | 6 | 12 | 0 | 6 | 50.00% | 100.00% |
| Influenza A | 24 | 6 | 12 | 0 | 6 | 50.00% | 100.00% | 24 | 11 | 10 | 2 | 1 | 91.70% | 83.30% | 24 | 12 | 12 | 0 | 0 | 100.00% | 100.00% |
| Influenza A N6 | 24 | 12 | 11 | 1 | 0 | 100.00% | 91.70% | 24 | 10 | 11 | 1 | 2 | 83.30% | 91.70% | n/a | n/a | n/a | n/a | n/a | n/a | n/a |
| Influenza A N8 | 24 | 12 | 12 | 0 | 0 | 100.00% | 100.00% | 24 | 11 | 12 | 0 | 1 | 91.70% | 100.00% | n/a | n/a | n/a | n/a | n/a | n/a | n/a |
| Influenza B | 24 | 10 | 12 | 0 | 2 | 83.30% | 100.00% | 24 | 10 | 11 | 1 | 2 | 83.30% | 91.70% | 24 | 11 | 11 | 1 | 1 | 91.70% | 91.70% |
| *Mycobacterium tuberculosis* | 24 | 10 | 12 | 0 | 2 | 83.30% | 100.00% | 24 | 8 | 11 | 1 | 4 | 66.70% | 91.70% | 24 | 7 | 11 | 1 | 5 | 58.30% | 91.70% |
| Orthopoxvirus | 24 | 4 | 12 | 0 | 8 | 33.30% | 100.00% | 24 | 9 | 11 | 1 | 3 | 75.00% | 91.70% | 24 | 10 | 11 | 1 | 2 | 83.30% | 91.70% |
| Respiratory Syncytial Virus | 24 | 5 | 12 | 0 | 7 | 41.70% | 100.00% | 24 | 11 | 12 | 0 | 1 | 91.70% | 100.00% | 24 | 11 | 12 | 0 | 1 | 91.70% | 100.00% |
| Sarbecovirus | 24 | 7 | 11 | 1 | 5 | 58.30% | 91.70% | 24 | 12 | 12 | 0 | 0 | 100.00% | 100.00% | 24 | 10 | 12 | 0 | 2 | 83.30% | 100.00% |
| SARS-CoV-2 | 24 | 11 | 12 | 0 | 1 | 91.70% | 100.00% | 24 | 12 | 12 | 0 | 0 | 100.00% | 100.00% | 24 | 11 | 12 | 0 | 1 | 91.70% | 100.00% |
| *Yersinia pestis* | 24 | 9 | 11 | 1 | 3 | 75.00% | 91.70% | 24 | 5 | 11 | 1 | 7 | 41.70% | 91.70% | 24 | 10 | 11 | 1 | 2 | 83.30% | 91.70% |

**Supplementary Table 5. Day-to-day sensitivity and specificity of ICECAP assays.**
Sensitivity and specificity metrics are reported separately for each testing day using the global positivity threshold. Results demonstrate reproducible assay performance across independent experimental runs and provide additional context for pooled performance values reported in Table 1.

| Assay | Inclusivity Organisms | Exclusivity Organisms |
| --- | --- | --- |
| *Acinetobacter spp.* | *Acinetobacter baumannii, Acinetobacter calcoaceticus, Acinetobacter pittii* | MS2, *Francisella tularensis, Actinomyces israelii, Cryptococcus neoformans* |
| *Enterobacter cloacae complex* | *Enterobacter asburiae, Enterobacter hormaechei, Enterobacter cloacae* | MS2, *Francisella tularensis, Actinomyces israelii, Cryptococcus neoformans* |
| *Actinomyces spp.* | *Actinomyces israelii, Actinomyces meyeri, Actinomyces naeslundii,* | MS2, *Enterobacter cloacae, Proteus mirabilis, Acinetobacter baumannii, Nocardia brasiliensis* |
| Sarbecovirus subgenus | SARS-CoV-2, SARS-CoV (gene fragment) | MS2, Human coronavirus 229E, Rhinovirus 39, Enterovírus A71 |
| Influenza A | Influenza A H1N1 (2009), Influenza A H1N1, Influenza A H2N2, Influenza A H3N2, Influenza A H3N8, Influenza A H4N6, Influenza A H5N2, Influenza A H6N2, Influenza A H7N7, Influenza A H8N4, Influenza A H9N2, Influenza A H10N7, Influenza A H11N9, Influenza A H12N5, Influenza A H13N6, Influenza A H14N5, Influenza A H15N9, Influenza A H16N3 | MS2, SARS-CoV-2, Influenza B |
| Influenza B | Influenza B (Victoria), Influenza B (Yamagata) | MS2, Human coronavirus 229E, Rhinovirus 39, Enterovírus A71 |
| Human Rhinovirus/Enterovirus | Rhinovirus 39, Rhinovirus 77, Rhinovirus 86, Human Rhinovirus C QCE, Coxsackievirus A6, Enterovirus A71, Coxsackievirus B5, Echovirus 11, Coxsackievirus A21, Coxsackievirus A24, Enterovirus D68 | MS2, SARS-CoV-2, Influenza B |
| Orthopoxvirus | Vaccinia (clinically relevant), Variola Major, Variola Minor | MS2, Human coronavirus 229E, Rhinovirus 39, Enterovírus A71 |
| *Cryptococcus spp.* | *Cryptococcus neoformans, Cryptococcus gattii* | *MS2, Enterobacter cloacae, Proteus mirabilis, Acinetobacter baumannii, Nocardia brasiliensis* |
| *Francisella tularensis* | *Francisella tularensis holarctica, Francisella tularensis novicida, Francisella tularensis tularensis* | *MS2, Enterobacter cloacae, Proteus mirabilis, Acinetobacter baumannii, Nocardia brasiliensis* |

**Supplementary Table 6. Organisms included in inclusivity and exclusivity testing panels.** Target organisms used for inclusivity evaluations and non-target organisms included in exclusivity mixtures are listed for each multi-target assay. Organisms were selected to assess taxonomic coverage and potential cross-reactivity under assay conditions

| Target | Strain | Product Number(s) | Source |
| --- | --- | --- | --- |
| *Acinetobacter baumannii* | Vitek 109234 | BAA-747 | ATCC |
| *Acinetobacter calcoaceticus* | 46 | 23055 | ATCC |
| *Acinetobacter nosocomialis* | NCTC 8102 | 17903A | ATCC |
| *Acinetobacter pittii* | 57.071.228 | 19004 | ATCC |
| *Actinomyces israelii* | F0345 | HM-98 | BEI |
| *Actinomyces meyeri* | VPI 8617 | 35568 | ATCC |
| *Actinomyces naeslundii* | 279 | 12104 | ATCC |
| *Bordetella holmesii* | Weyant et al. CDC F5101 [CDC 84-013939] | ATCC 51541 | ATCC |
| *Chlamydia pneumoniae* | AR-39 | ATCC 53592 | ATCC |
| Coxsackievirus A21 (Enterovirus C) | Kuykendall | VR-850 | ATCC |
| Coxsackievirus A24 (Enterovirus C) | DN-19 | VR-1662 | ATCC |
| Coxsackievirus A6 (Enterovirus A) | Gdula | VR-1801 | ATCC |
| Coxsackievirus B5 (Enterovirus B) | Faulkner | VR-185 | ATCC |
| *Cryptococcus gattii* | AIR265a | NR-43220 | BEI |
| *Cryptococcus neoformans* | NIH-306 | NR-50332 | BEI |
| CTX-M-1 | CDC 148 (*Klebsiella pneumoniae*) | CDC 148 | CDC AR Isolate Bank |
| CTX-M-2 | CDC 107 (*Klebsiella pneumoniae*) | CDC 107 | CDC AR Isolate Bank |
| CTX-M-9 | CDC 13 (*Escherichia coli*) | CDC 13 | CDC AR Isolate Bank |
| Echovirus 11 (Enterovirus B) | Gregory | VR-41 | BEI |
| *Enterobacter asburiae* | CDC 41497-78 | 35953 | ATCC |
| Enterobacter cloacae subsp. cloacae | CDC 442-68 | 13047 | BEI |
| *Enterobacter hormaechei* | LBM 93.03.067 | 700323 | ATCC |
| *Enterobacter kobei* | CDC 4012-00 | BAA-260 | ATCC |
| Enterovirus A71 (Enterovirus A) | USA/WA/2016-19522 | NR-51999 | BEI |
| Enterovirus D68 (Enterovirus D) | Fermon | ATCC VR-1826 | ATCC |
| *Francisella tularensis holarctica* | Live Vaccine Strain (LVS) | NR-646 | BEI |
| *Francisella tularensis novicida* | Utah 112 | NR-13 | BEI |
| *Francisella tularensis tularensis* | NIH B38 | NR-50 | BEI |
| Human Coronavirus OC43 | OC43 | NR-52727 | BEI |
| Human Coronavirus NL63 | NL63 | NR-44105 | BEI |
| Human Coronavirus 229E | 229E | NR-52726 | BEI |
| Human metapneumovirus | TN/83-1211 | NR-22227 | BEI |
| Influenza B Yamagata | B/Chongqing/Yongchuan/18/2007 | FR-361 | IRR |
| Influenza A H10N7 | A/mallard/Illinois/10OS4334/2010 | NR-35980 | BEI |
| Influenza A H11N9 | A/common goldeneye/Iowa/3192/2009 | NR-31134 | BEI |
| Influenza A H12N5 | A/mallard/Ohio/1688/2009 | NR-31136 | BEI |

| Target | Strain | Product Number(s) | Source |
| --- | --- | --- | --- |
| Influenza A H13N6 | A/gull/Maryland/704/1977 | NR-21663 | BEI |
| Influenza A H14N5 | A/mallard/Astrakhan/263/1982 | NR-21664 | BEI |
| Influenza A H15N9 | A/shearwater/Australia/2576/1979 | NR-21665 | BEI |
| Influenza A H16N3 | A/shorebird/Delaware/172/2006 | NR-21666 | BEI |
| Influenza A H1N1 | A/Puerto Rico/8/34 | NR-348 | BEI |
| Influenza A H1N1 (2009) | A/Wisconsin/629-D02452/2009 | NR-19810 | BEI |
| Influenza A H2N2 | A/Rockefeller Institute/5/1957 | NR-9678 | BEI |
| Influenza A H3N2 | A/Hong Kong/8/68 | NR-346 | BEI |
| Influenza A H3N8 | A/duck/Chabarovsk/1610/1972 | NR-43024 | BEI |
| Influenza A H4N6 | A/red knot/Delaware/541/1988 | NR-45153 | BEI |
| Influenza A H5N2 | A/duck/Pennsylvania/10218/1984 | NR-2763 | BEI |
| Influenza A H6N2 | A/turkey/Massachusetts/3740/1965 | NR-21654 | BEI |
| Influenza A H7N7 | A/equine/Prague/1956 | NR-35976 | BEI |
| Influenza A H8N4 | A/turkey/Ontario/6118/1968 | NR-21658 | BEI |
| Influenza A H9N2 | A/turkey/Wisconsin/1/1966 | NR-21659 | BEI |
| Influenza B Victoria | B/Texas/26/2008 | FR-360 | IRR |
| MS2 bacteriophage | N/A | 10165948001 | Sigma Aldrich |
| *Mycobacterium tuberculosis* | H37Ra | 25177 | ATCC |
| *Nocardia brasiliensis* | IMRU 845 | 19296 | ATCC |
| *Proteus mirabilis* | CDCS-17 | 43071 | ATCC |
| Respiratory Syncytial Virus | A2 | VR-1540 | ATCC |
| Rhinovirus 39 (Rhinovirus A) | 209 | VR-340 | ATCC |
| Rhinovirus 77 | 130-63 [V-185-001-021] | VR-1187 | ATCC |
| Rhinovirus 86 (Rhinovirus B) | 121564 Johnson [V-193-001-021] | VR-1196 | ATCC |
| SARS-CoV-2 (Wild Type) | 2019-nCoV/USA-WA-1/2020 | NR-52285 | BEI |
| SARS-CoV-2 B.1.17(Alpha) | hCoV-19/USA/CA_CDC_5574/2020 (UK) | NR-54020 | BEI |
| SARS-CoV-2 B.1.351 (Beta) | hCoV-19/South Africa/KRISP-K005325/2020 | NR-54009 | BEI |
| SARS-CoV-2 P.1 (Gamma) | hCoV-19/Japan/TY7-503/2021 | NR-54982 | BEI |
| SARS-CoV-2 B.1.617.2 (Delta) | hCoV-19/USA/PHC658/2021 | NR-55611 | BEI |
| Orthopoxvirus (Vaccinia) | Modified Vaccinia Ankara | VR-1566 | ATCC |
| *Yersinia pestis* | A1122 | NF-15 | BEI |

**Supplementary Table 7. Organisms, strains, and source materials used in this study.**
For each target organism, strain designation, catalog number, and source are provided. Materials included cultured organisms, commercially obtained reference strains, and synthetic nucleic acid controls where required.

| Target | Sequence |
| --- | --- |
| Variola (Major/Minor) | CUACAGAGUUGAUUGUAAACACAGAUAGUGAAUCGACUAUAGACAUAAUACUAUCU |
| SARS-CoV | AAGAACGGUGAACUCGAAGCACUCGAGACGCCCGUUGAUAGCUUCACAAAUGGAGCUAUC |
| | UGGUGUUAUCAGAUCAAUUUUUGCGCGCACACUUGAUGCAGCAAACCACUCAAUUCCUGA |
| | UGAUCAAGUCACUAUCGCUGGCGCAAAGUUGCGAUCACUCAACUUAGGUGAAGUCUUCAU |
| Human Rhinovirus C (QCE) | GCAACUAUGGGAUGGAACCAACUACUUUGGGUGUCCGUGUUUCUUGUUUUUCUUUAUAUA |
| | UGUGCUCACUUUGAGUCCUCCGGCCCCUGAAUGUGGCUAAUCCUAACCCCGUAGCUGUUG |

**Supplementary Table 8. Synthetic nucleic acid targets used in ICECAP evaluation.** Sequences are provided for synthetic targets utilized where organism acquisition was impractical or restricted, including selected high-containment or unavailable organisms. Synthetic materials were used for assay development and analytical testing in accordance with study design. A single conserved synthetic sequence was used for both Variola major and Variola minor. The three SARS-CoV and two QCE synthetic sequences were pooled for each target.
